# Pandia: rotating and orienting circular genomes for multiple sequence alignment by progressive variation-graph alignment

**DOI:** 10.64898/2026.12.17.774946

**Authors:** Alexandra Balicki, André Jørgensen, Nicola Alexandra Vogel, Joshua D. Rubin, Peter Wad Sackett, Gabriel Renaud

**Affiliations:** Department of Health Technology, Technical University of Denmark, Kongens Lyngby, Denmark; Australian Institute for Bioengineering and Nanotechnology, The University of Queensland, Brisbane, QLD, Australia; BASE Facility, The University of Queensland, Brisbane, QLD, Australia; Centre for Ancient Environmental Genomics, Globe Institute, University of Copenhagen, Copenhagen, Denmark; Centre for Molecular Medicine and Therapeutics, The University of British Columbia, Vancouver, BC, Canada; Department of Computer Science and Software Engineering, Université Laval, Québec City, Québec, Canada

## Abstract

Circular genomes, such as mitochondrial genomes, are stored as linear sequences that start at an arbitrary position and are given on an arbitrary strand. A multiple sequence alignment (MSA) of downloaded records therefore combines sequences that differ in rotation and strand, lowering its quality. General-purpose MSA programs can reverse-complement a sequence but cannot rotate it; MARS, a tool for rotating circular sequences, does not change their orientation, and anchor-based tools such as rotate require a sequence that occurs once in every genome. This study presents Pandia, which rotates and reverse-complements a set of circular genomes into a common frame before MSA. Pandia adds the genomes one at a time to a variation graph, in the order of a neighbor-joining tree built from strand- and rotation-invariant *k*-mer distances. Each genome is oriented by circular pairwise alignment to its closest relatives already in the graph, aligned to the graph by partial-order alignment between anchors taken from these alignments, and added to the graph as a circular path. A common start is then projected through the graph onto every path, and every sequence is cut at the homologous position, in a common orientation. Pandia was compared with MARS, with the clustering tool circuclust and with the reference-based tool anvi-reorient-genomes of anvi’o on 142 benchmark cases: 80 simulated sets of 10 to 50 mitogenomes and 62 cases derived from 10 empirical sets of 6 to 136 animal mitogenomes. Pandia offered accuracy comparable to that of these tools while requiring less run time in total and less memory in every case. Pandia is a self-contained C++ program that builds its graph without an external graph toolkit and requires no software other than the zlib library. It writes the graph in GFA format together with the rotated sequences and is available at https://github.com/grenaud/pandia.

## 1 Introduction

Mitochondrial genomes, plasmids and most bacterial chromosomes are circular, but databases store them as linear strings, for which the submitter must choose a first base and a strand. Animal mitogenomes are compact circular molecules with genes on both strands [1], and neither the first base nor the strand is fixed by the molecule itself. Therefore, records of homologous genomes produced by different submitters, assemblers and conventions start at different positions and may be on opposite strands. In an earlier survey of NCBI mitogenome records, Balicki [2] found cyclic shifts, entirely reverse-complemented records and records in which only part of the genome was reverse-complemented. Entirely reverse-complemented records also occur in the curated RefSeq database [3], for example NC_040161.1 and NC_063946.1 (Section 4.2).

Multiple sequence alignment (MSA) programs treat their input as linear. When two homologous circular genomes start at different positions, homologous segments appear in a different order in the two strings, meaning that a collinear alignment can match only part of them. A sequence given on the opposite strand shares almost no aligned columns with the others. The remedy for both problems is to rotate every genome and, where needed, reverse-complement it before alignment, so that all records start at the same homologous position and lie on the same strand.

General-purpose aligners can correct the orientation of a sequence but not its rotation. MAFFT, for example, can reverse-complement input sequences whose orientation disagrees with that of the others [4].^1^ Tools that rotate circular genomes follow one of three strategies. The first starts every genome at a landmark. Mitogenome assembly and annotation pipelines rotate each genome to start at an annotated gene, usually the tRNA-Phe gene, and reverse-complement it if this gene lies on the minus strand [5–7]; tools for bacterial genomes do the same with the *dnaA* gene [8, 9]. The program rotate [10] requires no annotation. It rotates each sequence to start at an anchor string supplied by the user, which it searches on both strands with a set number of mismatches, and it reverse-complements sequences in which the anchor is found on the minus strand. Sequences in which the anchor does not occur exactly once are removed from its output. The second strategy rotates every genome to match one reference genome. The program anvi-reorient-genomes of anvi’o [11] rotates and, where needed, reverse-complements circular genomes to match a reference genome, which it can select automatically. The program circuclust [12] first clusters the sequences by circular global alignment on both strands, with a minimum identity set by the user. The centroid of each cluster is its longest sequence. Every other member is rotated and, where needed, reverse-complemented to start at the position that aligns to the start of its centroid. Therefore, all members of a cluster share one frame, but members of different clusters do not. In both tools, every genome is aligned directly to a single reference or centroid. A genome that is too divergent from this reference may not align to it reliably; in circuclust, such a genome starts a new cluster with its own frame. The third strategy derives the rotations from comparisons among all sequences, without a landmark or a reference. CSA [13] and its successor CSA-MEM [14] cut every sequence within blocks shared by the whole set, whereas BEAR [15] and MARS [16] compare the sequences pairwise as circular strings and derive a rotation for every sequence from these cyclic comparisons. None of these four methods is described as reverse-complementing sequences. MARS, for example, rotates sequences but does not reverse-complement them [2]; therefore, its input must already be on one strand.

Two MSc theses from the authors’ research group explored variation graphs as an alternative [2, 17]. Both tools added mitogenomes one at a time to a variation graph built with the vg toolkit [18] and cut all genomes at the longest node shared by every path. The second tool, vgOrient, also oriented the genomes beforehand from circular *q*-gram distances [17]. On closely related sets, these tools gave alignments about as good as those obtained after MARS on rotated input and much better ones on reverse-complemented input. However, they often failed on divergent sets because of graph pruning and circularization problems in vg, and they were slower than MARS.

This study presents Pandia, which rotates and reverse-complements a set of circular genomes into one common frame for any MSA program; it does not compute the MSA itself (Section 2). Like the graph-based tools, Pandia adds the genomes one at a time to a variation graph and projects one start position onto all genomes through this graph. Unlike them, it builds the graph itself, in the order of a guide tree. Each genome is oriented by aligning it, on either strand, with the circular pairwise aligner of Pandia to its closest relatives among the genomes already in the graph. Anchors taken from these pairwise alignments fix the genome to the graph, and the stretches between them are aligned to the graph by partial-order alignment [19]. Each genome is stored as a circular path closed by a single edge, and its anchors are found without an index of the graph. Therefore, Pandia needs neither the circularization nor the pruning steps that limited the earlier tools, and it needs no external aligner or graph toolkit. Because the guide tree groups close relatives, these relatives have usually been added before a genome is reached. A divergent set can therefore be placed in one frame through chains of close relatives, even if its members are too divergent to align to a single reference. Like the methods of the second strategy, Pandia determines the strand of every sequence without a user-chosen reference; like those of the third strategy, it requires no landmark or annotation. For each sequence, it also reports independent *k*-mer checks of the start, the orientation and possible partial inversions. Pandia is a self-contained C++ program that requires no software other than the zlib compression library, and it writes the graph in the Graphical Fragment Assembly (GFA) format [20]. Pandia was compared with MARS, circuclust and anvi’o on simulated mitogenome sets with a known true alignment and on empirical animal mitogenome sets of 6 to 136 genomes. Since circuclust and anvi’o choose their references and the strand of each sequence automatically, they were included in this benchmark. In contrast, rotate requires a user-supplied anchor; therefore, it was compared with Pandia separately (Supplementary Section S1).

## 2 Methods

### Overview

Pandia takes as input a multi-FASTA file of circular sequences and outputs the same sequences, each rotated and, where needed, reverse-complemented so that all share one start position and one strand (Fig. 1). The method consists of four steps. First, it computes pairwise *k*-mer distances that are invariant to rotation and strand. Second, it builds a neighbor-joining guide tree from these distances, roots it at the midpoint and ladderizes it. The left-to-right leaf order of this tree is the order in which sequences are added to a variation graph. Third, it builds this graph progressively. The first sequence in the order, the seed, founds the graph as a circular path. Each further sequence is oriented by circular pairwise alignment to its closest relatives already in the graph. Anchors taken from these alignments fix it to bases of the graph, and the stretches between anchors are aligned to all paths of the graph by partial-order alignment. The sequence is then added to the graph as a new circular path. A sequence without a usable alignment instead founds a new, disconnected component of the graph. Fourth, it defines one start position on a backbone path, by default the path of the seed, and moves it to a node shared by the most sequences. This start is projected onto every other path through the nodes that it shares with the backbone, and each input sequence is cut at the projected position. The start of any other component is placed by *k*-mer voting. In addition, independent *k*-mer checks flag the results that they contradict. The parameter values given below are fixed unless an option is named.

**Figure 1:**
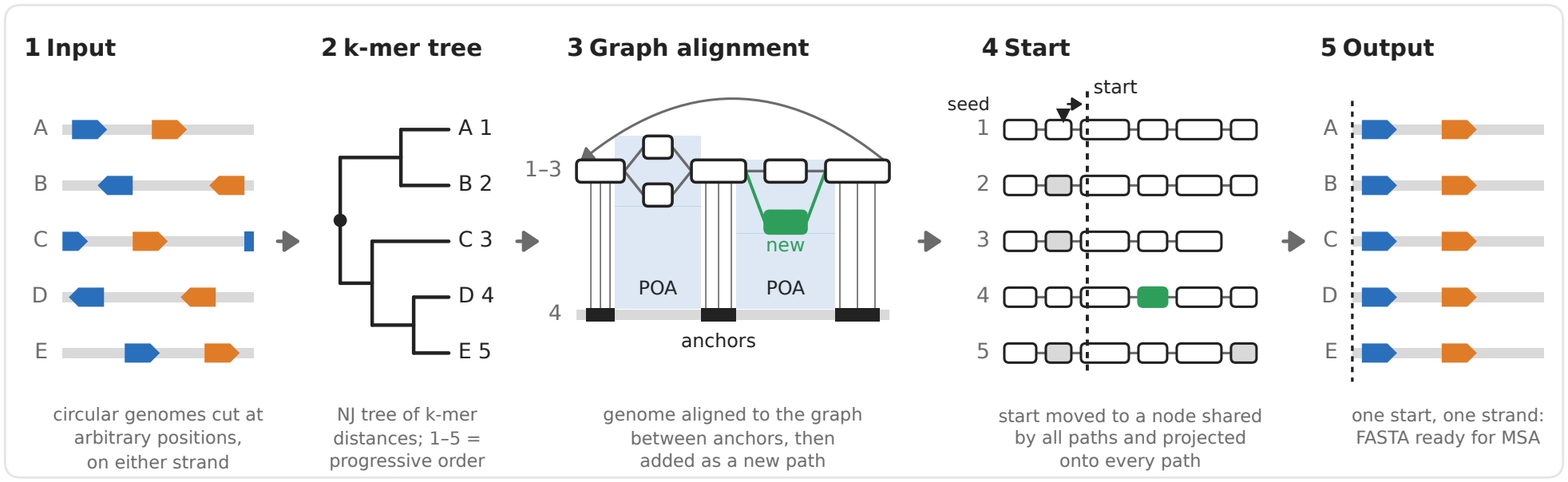
Overview of Pandia. (1) The input genomes (A–E) are cut at arbitrary positions and given on either strand; the blue and orange arrows mark two genes, and in genome C the cut falls within a gene. (2) A neighbor-joining tree is built from *k*-mer distances that are invariant to rotation and strand, rooted at the midpoint and ladderized; its leaf order (1–5) is the order in which the genomes are added to the graph. (3) The seed, the first genome in this order, founds a circular variation graph. Each further genome, here genome 4, is rotated into the frame of the graph and fixed to it by anchors (black), which are taken from its pairwise alignments to its closest relatives. The bases between two anchors are aligned to every branch of the graph between them by partial-order alignment (POA), and the genome is added as a new path; its bases that differ from the graph become new nodes (green). (4) In the compacted graph, each genome is a path through the nodes (rows); gray and green nodes are alternative branches, and a missing node is a deletion. The start, position 0 of the seed, is moved to the nearest node shared by all paths and projected onto every path. (5) Every genome is cut at the projected start and, where needed, reverse-complemented, so that all genomes share one start and one strand before MSA.

### 2.1 Input

The input is a multi-FASTA file, optionally gzip-compressed, with unique sequence names and sequences of at least 100 bp. The name of a sequence is the first word of its header. Pandia computes *k*-mers and alignments on a working copy of each sequence. In this copy, letters are uppercased, U is replaced by T, and every character other than A, C, G and T is replaced by N. A *k*-mer that contains N is skipped, and N is scored as a mismatch in every alignment. The output sequences, however, are cut from the original records, so that ambiguity codes and letter case are preserved. Where needed, they are reverse-complemented with the complement of each IUPAC code.

### 2.2 *k*-mer profiles and distances

Each sequence is circularized by appending its first *k −* 1 bases, so that every rotation of the sequence yields the same set of *k*-mers. Any *k*-mer that contains a non-ACGT base is skipped. For each sequence, Pandia stores three *k*-mer sets: the canonical set, in which a *k*-mer and its reverse complement are represented by the smaller of their 2-bit codes, and the forward (*F*) and reverse-complement (*R*) sets. The distance between two sequences is defined as the Mash distance 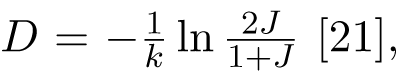 where *J* is the Jaccard index of their canonical sets. This distance is capped at 1 and is invariant to the cut point and the strand of either sequence. By default, *k* is set to ⌈log_4_(*L*(1 *− q*)*/q*)⌉ [21], clamped to the interval [9, 31], where *L* is the median input length and *q* = 0.01.

The *k*-mer sets are exact unless the longest sequence exceeds 500 kb. For such inputs, each of the three sets is replaced by a bottom-*s* sketch of hashed *k*-mers (*s* = 20,000), and *J* is estimated from the canonical sketches as in Mash.

The relative strand of two sequences *a* and *b* is inferred by comparing *cis* = *|F* (*a*) *∩ F* (*b*)| with *trans* = *|F* (*a*) *∩ R*(*b*)|; with sketches, these are intersections of sketches. The inference is considered conclusive when the larger of the two counts is at least 20 and at least twice the smaller. In this way, Pandia computes the strand of each sequence relative to the backbone sequence (Section 2.10). When this strand is conclusive, it is compared with the output strand, and the result is given in the report column kmer_agrees. However, the *k*-mer strand never sets the strand of a placed sequence; it serves only as the strand fallback for unplaced sequences without voting evidence.

Several steps place a query sequence *q* in the coordinate frame of another sequence *f* by *k-mer diagonal voting*. The *k*-mers (*k* = 15) that occur once in *f* are matched to both strands of *q*, and each match votes for a circular diagonal. Votes are counted in max(1, ⌊|*q*|/64⌋) bins of at least 64 bp. If there are at least three bins, the count of each bin is summed with those of its two neighboring bins. The strand of *q* is given by the strand and bin with the most votes. Within these three bins, the diagonal of the matching *k*-mer closest to position 0 of *f* gives the position in *q* that is homologous to position 0 of *f*. On the reverse strand, this position refers to the reverse complement of *q*. At least 20 such votes are required; if fewer are found, voting is repeated with *k* = 11 and a minimum of 10 votes.

### 2.3 Guide tree and progressive order

A neighbor-joining tree [22] is built from the distances *D* and rooted at the midpoint of its longest leaf-to-leaf path [23]. The tree is then ladderized; at every internal node, the children are sorted by the length of the branch leading to them, shortest first. Remaining ties are broken by subtree height and then deterministically by the input indices of the leaves.

The left-to-right leaf order of the ladderized tree is the progressive order. Its first leaf, the seed, is reached from the root by always following the shorter branch. Because the leaves of every subtree are contiguous in this order, sequences tend to be added soon after relatives from their own subtree. This does not guarantee, however, that the nearest relative of a sequence is added before it. Each sequence is therefore aligned to its closest relatives among all placed sequences, not to its predecessor in the order (Section 2.6). The input order is used instead when there are fewer than three sequences or when the option --order input is given.

### 2.4 Variation graph

Pandia represents the placed sequences as a variation graph [18], a directed graph whose nodes carry sequence and in which every placed sequence is a path. While the graph is built, every node carries a single base, and these nodes are called bases below. Each placed sequence is stored in its frame, that is, its working copy (Section 2.1) oriented and rotated as placed. The graph contains one circular path per frame: consecutive bases of the frame are joined by an edge, and its last base is joined to its first base by a closing edge. The graph satisfies three invariants. First, every path spells its frame exactly. Second, a path visits each base at most once. Third, the graph without its closing edges is acyclic. The third invariant holds because the graph bases of an alignment to the graph increase in rank, and a graph base is reused for a new path only if its rank exceeds that of the base reused before it (Section 2.8). The rotation of each frame to the origin of its component (Section 2.6) lets such an alignment span the whole sequence. The bases are kept in a topological order of the graph without closing edges, which is recomputed after each sequence is added. This order is computed with Kahn’s algorithm [24], one component after another in the order of their founding, with a first-in, first-out queue that starts from the bases without incoming edges in the order of their creation. The rank of a base is its position in this order.

The seed founds the graph as a chain of new bases. Before it does so, its working copy is rotated so that its first base is the center of its best-supported 300 bp window. The support of a *k*-mer position is the number of other sequences whose canonical set contains the canonical *k*-mer at this position. The support of a window is the sum of the support over its 300 positions, and ties are broken in favor of the first window. The first base of this frame is the origin of the graph. Because every pairwise alignment uses the frame of the placed sequence as the reference, the circular junction of every alignment to the seed lies in a conserved region (Section 2.5). The origin does not define the output start, which by default is position 0 of the seed as given in the input (Section 2.10). The rotation is skipped when the *k*-mer sets are sketched or when the option --no-conserved-origin is given.

A sequence that founds a new component (Section 2.9) is added in the same way, as a chain of new bases that is disconnected from the rest of the graph, and the first base of its frame is the origin of this component. Two paths belong to the same component if they share a base. Since a sequence is aligned only to the component of its relatives, components never merge.

### 2.5 Circular pairwise alignment

Each sequence is first aligned to individual placed sequences with a pairwise aligner for two circular sequences, a reference *r* and a query *q*. The reference is fixed, and the query is tried on both strands. The aligner first finds anchors, which are *k*-mers (*k* = 15) that occur once in *r* and once in *q*. For each strand of *q*, the anchors vote for a circular diagonal as in diagonal voting (Section 2.2), and the strand with the most votes is retained. At least 20 votes are required; if fewer are found, the anchors are computed again with *k* = 11, with the same minimum. A pair without 20 votes for either *k* has no alignment. The query is then oriented and rotated so that its position homologous to position 0 of *r* comes first. As a result, the two sequences are approximately collinear from their first bases onward. If anchors with *k* = 15 cover less than 95% of the query, anchors with *k* = 11 are added to increase their density in divergent regions.

Anchors on the same diagonal that overlap or abut are merged into segments of exact matches. A chain of collinear segments is then computed by dynamic programming over the segments sorted by their reference position, as in minimap2 [25]. A segment may follow one of the 50 preceding segments, provided that both sequences advance and that the distance between the two segments is at most 20,000 bp plus the length difference of *r* and *q*. Each segment adds the number of its bases that do not overlap the previous segment. Each change of diagonal by *g* bases costs min(0.01*kg,* 20) + 0.5 log_2_ *g*, where *k* is the *k*-mer size that gave the votes. This is the gap cost of minimap2, except that its linear part is capped at 20. With *k* = 15, the cap is reached at *g* = 134. Therefore, an indel of 5 kb, for example a duplicated control region, costs about 26, whereas an indel of 150 bases costs about 23.6. Such a long indel does not break the chain. The chain with the highest score is retained, and overlaps between consecutive segments are trimmed.

The gaps between consecutive segments are aligned globally with affine gap costs [26]. The circular junction, from the end of the last segment to the start of the first segment, is aligned as one further gap, so that no alignment is lost at the cut point of either sequence. A match scores +1 and a mismatch *−*1, and a gap of length *l* scores *−*2 *− l*. A gap whose dynamic-programming matrix exceeds 50,000 cells is first seeded again with 11-mers that occur once within each of the two gap sequences. These anchors are chained from one corner of the gap to the other with the same gap cost, where *k* is now the size of the gap anchors and the distance between two segments is at most 20,000 bp. The remaining sub-gaps are filled in the same way, with 9-mers, up to three levels of seeding. A large gap without such a chain, or one that remains after three levels, is aligned within a band that contains the diagonals of both of its corners and 64 diagonals on either side. If this band exceeds 5 *×* 10^7^ cells, the gap is left unaligned.

A global alignment places every base in a column, including bases without homology, for example in a partially inverted segment or in a non-homologous control region. Therefore, the columns of the circular alignment are classified as match, mismatch, gap opening or gap extension and divided into homologous and chance stretches by the Viterbi algorithm [27] with two states. The column frequencies of the chance state are those observed in alignments of random sequences with the same scores. Those of the homologous state are observed in alignments of a random sequence with a descendant simulated at 0.3 substitutions and 0.03 indels per site. Both are calibrated once by simulation with a fixed random seed. Each column contributes the log-odds of its class, bounded so that a match never counts against homology and a mismatch or a gap never counts for it. A switch between the two states is penalized by 10 on the natural-logarithm scale. For closely related pairs, the segmentation is repeated with a stricter homologous state, so that short chance stretches are also recognized. Its substitution rate is twice the fraction of mismatches among the homologous match and mismatch columns, plus 0.02, rounded up to 0.01 and at least 0.12. This model is used only when at least 100 homologous columns are matches or mismatches and its rate is below 0.3. The second pass then replaces the labels of the first pass, with one exception. A stretch that the first pass classifies as homologous and the second pass as chance stays homologous if it is at least 400 columns long, since chance stretches of this length are unlikely between sequences that are homologous elsewhere. The query bases in chance stretches are left unmapped.

The aligner returns the strand of *q* and a map from each position of the oriented query to a position of *r*, or to none. The identity is the number of matches divided by the number of homologous columns, gap columns included. The aligned fraction is the fraction of query bases that are mapped.

### 2.6 Progressive placement

After the seed, sequences are added one at a time in the progressive order. To add a sequence *q*, the placed sequences are sorted by their distance *D* to *q*, ties by input index. The sequence *q* is aligned with the pairwise aligner to the frames of the *R* = 4 closest of them (option --relatives). An alignment is usable if its identity is at least 0.5 (option --min-identity) and its aligned fraction is at least 0.5 (option --min-aligned). If none of these alignments is usable, *q* is aligned to the next *R* placed sequences. A sequence that still has no usable alignment is treated as described in Section 2.9.

The usable alignments can involve relatives from different components. The sequence *q* joins the component with the most aligned bases, summed over its usable alignments; ties are broken in favor of the component of the closest relative with a usable alignment. Its strand is the strand of its alignment to the closest usable relative in this component. Only the usable alignments to this component on this strand are used further. They serve to find anchors between *q* and the graph, which differ from the *k*-mer anchors of the pairwise aligner. Anchors are taken from stretches of at least 12 consecutive query positions that are aligned to consecutive positions of a relative with identical bases. Each base of such a stretch is an anchor, which pairs the query position with the graph base that the path of the relative visits at the aligned position. Anchors are collected from the relatives in order of increasing distance, and an anchor whose query position or graph base is already taken by a closer relative is discarded.

The sequence *q* is then rotated into the frame of the graph, so that its first base is homologous to the origin *g*_0_ of its component. The rotation is taken from the closest relative that has anchors and whose path visits *g*_0_. For each anchor of this relative, let *d* be the distance from *g*_0_ to the anchored base along the path of the relative. Let *p* be the query position of the anchor with the smallest *d*, and let *h* be the number of query bases between *p* and the previous anchored query position of this relative, counted circularly. The frame of *q* then starts at position (*p −* min(*d, h*)) mod *|q|* of the oriented sequence. In a complete genome, *h* rarely limits the rotation, and the frame starts at the base homologous to *g*_0_. In a sequence that lacks the region after *g*_0_, for example a fragment, the bound keeps bases of *q* that are homologous to the end of the frame of the graph from being placed at the head of the frame of *q*, out of collinear order. If no relative with anchors visits *g*_0_, the closest relative with anchors is used, and *d* is counted from the first base of its path. If no relative has anchors, the frame of *q* is its oriented sequence, and no base of *q* is aligned to the graph.

The frame of *q* is aligned to the graph between the anchors (Section 2.7) and then added to the graph as a new path (Section 2.8). The identity and aligned fraction reported for *q* are those of its alignment to the graph. A sequence whose alignment to the graph has an aligned fraction below 0.5 (option --min-aligned) is treated as a sequence without a usable alignment (Section 2.9). A sequence with an aligned fraction of 0.5 to 0.9 is added, and the report notes it as a partial alignment.

### 2.7 Alignment to the graph

Anchors at consecutive query positions whose graph bases are joined by an edge other than a closing edge form a run. The anchors are chained by selecting the set of runs with the largest total length in which every run begins after the end of the previous run, both in query position and in rank; this set is computed as a weighted longest increasing subsequence. An increasing rank does not imply a path, for example when two relatives supply anchors on the two branches of a bubble. Therefore, if two consecutive runs of the chain are not connected by a path in the graph, the shorter of the two is removed, or the later one if they are equally long. If the earlier run was removed, the later run is checked again against the run that precedes it. Finally, three bases are removed from each end of every chained run, and a run of at most six bases keeps only its middle base. As a result, the alignment, rather than the route of one relative, chooses among the branches next to a variant. Without this trimming, two sequences that share a variant could add two routes with the same spelling to the graph.

The query bases between two consecutive anchors are aligned to all bases that lie on a path from the first anchor base to the second, globally in both. These bases carry the variation of every sequence already in the component, not only that of the relatives. The alignment is a partial-order alignment [19] with affine gap costs [26], scored as the pairwise alignment. Let *x*_1_ *· · · x_m_* be the query bases of such a piece, *a* and *b* its two anchor bases, and *V* the graph bases on paths from *a* to *b*, in topological order. For *v ∈ V*, let *c_v_* be its base and *P* (*v*) its predecessors in *V ∪ {a}*, and let *σ*(*c, x*) = 1 if *c* = *x* ≠ N and *σ*(*c, x*) = *−*1 otherwise. For *v ∈ V* and 0 *≤ j ≤ m*,

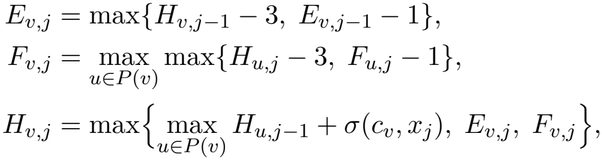

where *H_v,j_* is the best score of an alignment of *x*_1_ *· · · x_j_* to a path from *a* that ends at *v*, and *E_v,j_* and *F_v,j_* are the best scores of such alignments that end with an insertion of *x_j_* or a deletion of *v*, respectively. The anchor base is the source, with *H_a,_*_0_ = 0, *H_a,j_* = *−*2 *− j* for *j >* 0 and *F_a,j_* = *−∞*; terms with *j −* 1 *<* 0 are *−∞*. The score of the piece is the maximum of *H_u,m_* over the predecessors *u* of *b* in *V ∪ {a}*, and its alignment is obtained by traceback, in which ties are broken in favor of a match or mismatch, then of an insertion and then of a deletion. The query bases before the first anchor and after the last anchor are aligned in the same way. However, their path may start, or end, at any graph base within *m* + 64 bases of the anchor, and the graph bases before its start, or after its end, are not penalized.

A piece with more than 50,000 cells is aligned within a band. For each graph base, the band contains the query offsets *j* that are consistent with its shortest and longest distances from *a* and with those to *b*, that is, the intersection of the two ranges, or their hull if they do not overlap, extended by 64 on either side. This band follows each branch of a bubble separately, so that it remains narrow when only one branch carries a long insertion. A piece between two anchors is aligned again within the hull of the two ranges if no path fits in the band, if the banded alignment passes through a cell on the edge of the band, or if it scores less than 0.5 per query base, provided that the hull contains more cells than the band and at most 5 *×* 10^7^ cells. The second alignment replaces the first if the first failed or if it scores at least 20 more. The pieces before the first anchor and after the last anchor are banded by their distances from their single anchor and are not aligned again. A piece whose band exceeds 5 *×* 10^7^ cells, or that has no path through its band, is left unaligned.

The columns of the whole circular alignment are then divided into homologous and chance stretches as in the pairwise aligner (Section 2.5). Query bases in chance stretches and in unaligned pieces are treated as insertions. The identity is the number of matches divided by the number of homologous columns, including insertion columns and deletion columns, that is, graph bases skipped between two aligned bases. The aligned fraction is the fraction of query bases in homologous match and mismatch columns.

Because the anchors at each query position come from the closest relative that has one there, anchors from two relatives can fall on two branches of a bubble that no path joins. This occurs, for example, when one relative carries its own copy of a region next to a partial inversion. The chain then keeps only one branch, and the query bases anchored on the other branch are left to the clean-up as chance. Therefore, if the anchors come from two or more relatives and at least 100 anchored query positions do not fall in homologous match or mismatch columns, the query is aligned again with the anchors of each relative alone. The alignment with the most homologous matches is retained, and ties are broken in favor of the alignment with all anchors and then of the closest relative.

### 2.8 Augmentation and compaction

The aligned sequence is added to the graph as a new path. A query base in a homologous column with a graph base of the same letter reuses that base, provided that the rank of this base exceeds that of the base reused before it; an alignment to the graph always satisfies this condition. Every other query base, whether mismatched, inserted or in a chance stretch, becomes a new base. Consecutive bases of the path are joined by an edge, which is added if it is missing, and the last base is joined to the first by a closing edge. In this way, a substitution creates a bubble, an insertion creates a new branch, and a deletion creates an edge that bypasses graph bases. The reused bases follow one another in increasing rank, so the three invariants of the graph are preserved (Section 2.4).

When all sequences have been added, the graph is compacted. A base is merged into the node of its predecessor if it has a single incoming edge, this edge is not a closing edge, the predecessor has no other outgoing edge, and no path starts at the base. The resulting nodes are divided into nodes of at most 32 bp and numbered in topological order. Each path becomes a list of nodes, all visited on the forward strand, and a path visits each node at most once. Since the frame of every sequence is known, a position on its path translates directly into a position of the input sequence.

### 2.9 Sequences without a usable alignment

A sequence without a usable alignment founds a new component of the graph. It is oriented and rotated by diagonal voting against its closest placed sequence, or kept as given if voting gives no evidence, and its frame is added as a disconnected chain of new bases (Section 2.4). Later sequences can align to it as to any placed sequence and thereby join its component. With the option --no-components, such a sequence is left unplaced instead.

The start of every further component is tied to the reference component (Section 2.10) by consensus *k*-mer voting. Each member of the component is placed by diagonal voting against the outputs of its three closest reference-component sequences. Each of these estimates is projected through the graph of the component onto the path of its founder, as described in Section 2.10. The majority strand and the circular median position of the estimates define the start on this path, which is then projected onto every member without snapping. Members of such a component are flagged as lower confidence. If there is no estimate, a component of two or more sequences is rotated consistently within itself, from position 0 of its founder in input orientation, but its members are reported as unplaced; a single such sequence is left unplaced.

### 2.10 Cutting

The reference component is the component with the most members. Ties are broken in favor of the component that contains the seed and then of the component whose members include the smallest input index. The start is a position on a backbone path, the path of the backbone sequence, which by default is the seed. It is defined according to the option --start:

**seed** (default): position 0 of the seed in its input orientation. If the seed is not in the reference component, the founder of that component is the backbone sequence instead. The output strand is the input orientation of the backbone sequence.

**ref:NAME**: position 0 and orientation of the named sequence, which is the backbone sequence. Its component becomes the reference component. The named sequence is cut at its own position 0 unless the start is snapped.

**anchor**: the first base of the longest backbone node that is visited by the most full-length members of the reference component (see below), where the backbone sequence is that of seed mode. Ties are broken in favor of the first such node on the backbone. The output strand is the orientation of the backbone path.

**motif:FASTA**: the position and strand homologous to the first base of a sequence such as a gene. Only the first record of the file is used. This motif is aligned to both strands of the path of the seed and of the path of the founder of every other component, with the scores of Section 2.5, except that N scores 0. The motif is aligned over its whole length, and the path is treated as circular with free ends. The best hit defines the start, the backbone sequence and the reference component. Its score must be at least the best score of 20 shuffled copies of the motif, aligned to the path of the best hit, plus 6. In addition, it must be at least 0.2 times the number of motif bases other than N. Otherwise, the run stops with an error.

A member of the reference component is full-length if the backbone nodes that its path visits cover at least half of the length of the backbone; if no member is full-length, all members are counted as such. This rule excludes fragments. A short fragment aligned over its whole length would otherwise restrict the nodes shared by the most paths to its own stretch and move the start of every sequence there.

Except in anchor mode, the start is then snapped to a node shared by the most reference-component sequences. The coverage of a backbone node is the number of counted paths that visit it. Only full-length members that are founders or are aligned to the graph over at least 90% of their length are counted; if there are none, all full-length members are counted. In seed mode, the nodes with maximum coverage are grouped into runs of consecutive backbone nodes that every counted path visiting them also traverses consecutively. A short node shared by all paths can arise by chance in a divergent region, where the alignments of two clades to the graph place an indel at different positions. Among the bases of the nodes with maximum coverage, the start therefore moves to the one that minimizes the circular distance from the start plus 20 bp for each base by which the run containing that base is shorter than 4 bp. Ties are broken in favor of the nearer base and then of the first base. The run length of 4 bp and the penalty of 20 bp were chosen on the simulated cases of the main benchmark. The results on independently simulated sets, which were not used for this choice, are given in Section 4.4. Snapping has no distance limit in seed mode, so the seed itself may be cut at a position other than its input position 0. In ref: and motif: modes, however, the start is kept if its node has maximum coverage. Otherwise, it moves to the nearest base of a node with maximum coverage, but only if this base is within 100 bp (option --snap-max). Snapping can be disabled with the option --no-snap.

The start is projected onto the path of every member of the reference component through the nodes that this path shares with the backbone. If the path visits the backbone node that contains the start, the member is cut at the same offset within this node. Otherwise, the nearest shared node before or after the start on the backbone is used, and ties are broken in favor of the node before the start. The remaining backbone distance from the nearest base of this node to the start is extrapolated along the path of the member and given in the report, with a note when it exceeds 200 bp. A member whose path shares no node with the backbone is left unplaced. Since all paths of a component are in the orientation of its founder, the output strand of a member follows from the orientation of its frame and the orientation of the start. The projected position on the path is converted into a position of the input sequence through the rotation and strand of the frame, and the original record is cut there. The other unplaced sequences, which exclude the members of a component rotated from the start of its founder (Section 2.9), are rotated and oriented by diagonal voting against the output of the first of their three closest placed sequences that provides voting evidence. They are reported as low confidence. Unplaced sequences without voting evidence are not rotated. They are oriented by their strand relative to the backbone sequence (Section 2.2) if that strand is conclusive and are otherwise left as given.

### 2.11 *k*-mer checks

Finally, each output sequence is compared with the outputs of its four closest relatives in *D*. Sequences that were not rotated are excluded from the orientation and start checks, both as checked sequences and as relatives. The orientation is checked by diagonal voting over the whole sequences. A sequence is flagged if more of its relatives match it on the opposite strand than on the same strand, and its start is then not checked.

Only relatives that match on the same strand, with the minimum number of votes given in Section 2.2, are used to check the start. For each such relative, the offset between the two starts is estimated from anchors, which are *k*-mers (*k* = 15) that occur once in each of the two sequences. The anchors are taken within 1,500 bp of the start of the relative, separately on its left and right flanks. Anchors near the starts are used because an estimate from anchors across the whole circle is shifted by length differences elsewhere in the genome, for example in the control region of mitogenomes. On each flank, the 10 non-overlapping anchors closest to the start are retained. The estimate is the median offset of the largest group of anchors whose offsets lie within a 50-bp window, and this group must contain at least three anchors. Unless both flank estimates exist and agree within 50 bp, the flanks are estimated again with *k* = 11. These estimates replace the first if they agree or if a flank lacked evidence with *k* = 15.

If the two flanks agree, their mean is the offset for this relative. Otherwise, the offset is the candidate with the smallest absolute value. The candidates are the two flank estimates, a pooled estimate and the whole-sequence voting estimate. The pooled estimate is obtained in the same way from up to 20 non-overlapping anchors within 1,500 bp of either start, and its group must contain at least five anchors. It is computed with *k* = 15, or with *k* = 11 if *k* = 15 gives no estimate. A relative contributes an offset only if at least one of the flank and pooled estimates exists. A sequence is flagged if the absolute value of the median offset over its relatives exceeds 250 bp (option --start-check-bp). If relatives match on the same strand but none provides an offset, the start is reported as not checked and is not flagged. The start of a sequence without voting evidence from any relative is not checked either.

In addition, each output sequence is screened for partial inversions with *k* = 15. This check uses the four closest relatives in *D* among all output sequences, including those that were not rotated. A relative is used only if at least as many *k*-mers of the sequence occur in it on the same strand as on the opposite strand. The sequence is divided into circular windows of 500 bp with a step of 250 bp. In each window, the *k*-mers of the sequence that occur in a relative on the same strand and on the opposite strand are counted. A window matches a relative on the opposite strand if it has at least eight opposite-strand hits and more than twice as many opposite-strand as same-strand hits; the same rule with the strands exchanged defines a match on the same strand. A window is marked if at least half of the used relatives match it on the opposite strand and if these relatives outnumber those that match it on the same strand. A circular run of *w* marked windows spans (*w −* 1) *·* 250 + 500 bp. If the longest run spans at least max(500 bp, 0.03*l*), where *l* is the length of the sequence, the sequence is reported as a possible partial inversion.

### 2.12 Outputs

Pandia writes up to seven files that share the prefix given with the option -o. The main output (.fasta) contains the rotated and oriented sequences with their original headers, in input order or, with the option --output-order tree, in progressive order. The compacted graph is written in GFA 1.0 format [20] (.gfa), with one segment per node, one link per edge and one path per sequence in the graph; each path is named after its sequence and spells its frame. Pandia also writes a per-sequence report (.report.tsv), the guide tree in Newick format (.tree.nwk, when one is built), the progressive order (.order.txt), the distance matrix (.distances.tsv) and a summary of the run with all parameter values and the size of the graph (.run.json).

For each sequence, the report gives the placement, the output strand and the 0-based cut position in the input. It also gives the identity and aligned fraction of its alignment to the graph (Section 2.7), the number of extrapolated bases, the number of bases in backbone nodes that its path visits, the length of a possible inversion, the *k*-mer strand evidence (column kmer_agrees), the component, the *k*-mer start offset and notes.

At the end of a run, Pandia writes to the standard error stream the number of flagged sequences and the names of up to ten of them. A sequence is flagged if its output strand disagrees with its conclusive *k*-mer strand (kmer_agrees is NO). It is also flagged if its notes report a possible partial inversion, a start or orientation that disagrees with its close relatives, or a sequence that was not rotated. Finally, it is flagged if its notes report lower confidence, because its component was tied to the reference component by voting, low confidence, because it was rotated by voting alone, or a component that could not be related to the reference component. The exit status is 0 if every sequence was placed, 2 if some sequence could not be placed and 1 on error.

### 2.13 Implementation

Pandia is a self-contained program. It is written in C++17, depends only on the C++ standard library and zlib, and calls no external program; in particular, it builds, aligns to and compacts its variation graph itself and needs no graph toolkit or external aligner. Pandia reads the input file given with the option -i and writes its outputs with the prefix given with the option -o. By default, it uses four threads (option -t) for the *k*-mer profiles, the distance matrix, the pairwise alignments of each sequence to its relatives and the per-sequence checks. Sequences are added to the graph one at a time, because the alignment of each sequence depends on all sequences added before it. Results are stored by sequence index and notes are added in input order, so that the output, including the graph, is identical for any number of threads. Pandia version 2.0.0 is released under the MIT license.

## 3 Benchmark design

Pandia was compared with MARS [16], circuclust [12] and the program anvi-reorient-genomes of anvi’o [11] on simulated and empirical mitogenome sets in which the start position and strand of the sequences had been randomized and the ground truth had been recorded. For baseline purposes, the manipulated input was also evaluated without processing (“raw input”). circuclust and anvi’o were included because they choose their references and the strand of each sequence automatically. Because rotate [10] requires a user-supplied anchor string, it was compared with Pandia separately on the same cases (Supplementary Section S1).

### 3.1 Simulated mitogenomes

Simulated sets were generated with AliSim [28] (IQ-TREE 2.4.0). For each set, a random Yule (pure-birth) tree [29] with *n* leaves was scaled so that its root-to-tip distance equaled the depth *d*, in substitutions per site. Since the tree is ultrametric, this distance is the same for all leaves. The root sequence was the mitogenome of the pig (*Sus scrofa*; NC_000845.1, 16,613 bp), which contains only A, C, G and T. Sequences evolved under the HKY model [30] with a transition/transversion ratio *κ* = 10, base frequencies A 0.32, C 0.26, G 0.13 and T 0.29, and Gamma-distributed rate heterogeneity [31] with four categories and shape parameter 0.4. Insertions and deletions each occurred at a rate of 0.03 relative to the substitution rate, with lengths drawn from a Zipfian (power-law) distribution with exponent 1.7 and a maximum of 40 bp. AliSim outputs the true alignment of the leaf sequences, from which all-gap columns were removed. The leaf sequences without gaps served as the unrotated reference sequences.

Sets of *n* = 10 genomes were simulated at depths 0.02, 0.05, 0.1, 0.2, 0.3 and 0.4 and manipulated in modes R and R+RC (Section 3.2), with five replicates per depth and mode. Sets of *n* = 25 genomes (three replicates) and *n* = 50 genomes (two replicates) were simulated at depths 0.02, 0.1 and 0.3 in mode R, and at depth 0.1 in mode R+RC. This resulted in 80 simulated cases, each with its own random seed. Table 1 lists the mean pairwise identity at each depth.

**Table 1:** Mean pairwise identity of the simulated genomes. Identity was computed from the true alignment over the columns in which both sequences have a residue and was averaged over all pairs of sequences and then over the replicates of the cases in mode R. Range: minimum and maximum over replicates.

| *n* | depth | replicates | mean identity | range |
|---|---|---|---|---|
| 10 | 0.02 | 5 | 0.9719 | 0.9664–0.9769 |
| 10 | 0.05 | 5 | 0.9375 | 0.9316–0.9447 |
| 10 | 0.1 | 5 | 0.9025 | 0.8856–0.9329 |
| 10 | 0.2 | 5 | 0.8366 | 0.8239–0.8471 |
| 10 | 0.3 | 5 | 0.8156 | 0.7855–0.8604 |
| 10 | 0.4 | 5 | 0.7670 | 0.7477–0.8035 |
| 25 | 0.02 | 3 | 0.9729 | 0.9709–0.9748 |
| 25 | 0.1 | 3 | 0.9034 | 0.8936–0.9152 |
| 25 | 0.3 | 3 | 0.7890 | 0.7867–0.7912 |
| 50 | 0.02 | 2 | 0.9757 | 0.9721–0.9792 |
| 50 | 0.1 | 2 | 0.9004 | 0.8993–0.9015 |
| 50 | 0.3 | 2 | 0.7921 | 0.7875–0.7967 |

### 3.2 Manipulations

Each benchmark case was obtained by manipulating a set in one of three seeded modes: rotation (R), rotation and reverse complement (R+RC), and partial inversion (R+PI). Each mode acts on every sequence independently. In mode R, the start of each sequence was moved to an offset drawn uniformly from all positions. In mode R+RC, each rotated sequence was additionally reverse-complemented with probability 0.5. In mode R+PI, each sequence was first selected with probability 0.5. In a selected sequence, one to five non-overlapping segments of 200–3,000 bp, covering at most 25% of the genome in total, were reverse-complemented in place. The number of segments was drawn uniformly from one to five. A segment that could not be placed without overlap and within this limit in 100 attempts was dropped. Each sequence was then rotated and reverse-complemented with probability 0.5. In mode R+PI, the reference for evaluation is the sequence with its inversions applied, and no column-level ground truth is available.

### 3.3 Empirical datasets

Ten sets of complete animal mitogenomes (16,101–19,656 bp), including RefSeq records [3], were assembled from GenBank (Table 2). Four of these sets come from earlier work on this problem. Suina and Animals10 were used by Balicki [2]. The first contains seven *Sus* genomes from four species and the warthog *Phacochoerus africanus*, whereas the second contains eight placental mammals, the saltwater crocodile and the coelacanth *Latimeria chalumnae*. Apes6 and Mammals22 are the medium and hard test sets of Jørgensen [17], respectively. The former consists of six genomes of *Pan*, *Gorilla* and *Pongo*, and the latter of 22 mammals, mostly primates, together with the pig, the pygmy hog, two duikers and the fin whale.

**Table 2:** Empirical datasets. Records: number of records returned by the NCBI search from which the set was sampled.

| set | content | genomes | records |
|---|---|---|---|
| Suina | *Sus* and *Phacochoerus* | 8 | – |
| Apes6 | *Pan*, *Gorilla*, *Pongo* | 6 | – |
| Animals10 | mammals, crocodile, coelacanth | 10 | – |
| Mammals22 | mostly primates | 22 | – |
| Hominoidea | apes | 18 | 34 |
| Haplorrhini | simians and tarsiers | 134 | 462 |
| Eutheria | placental mammals | 115 | 2,656 |
| Mammalia | mammals | 111 | 2,767 |
| Tetrapoda | tetrapods | 123 | 6,455 |
| Sarcopterygii | lobe-finned fishes and tetrapods | 136 | 6,467 |

The remaining six sets sample increasingly broad clades, from Hominoidea to Sarcopterygii. The NCBI Nucleotide search of Balicki [2] for complete mitochondrial genomes of 16–20 kb was repeated for each clade. This search excludes records describing individual isolates, strains, breeds or haplotypes, unverified records, human sequences and records not identified to species. A random sample of fixed size was drawn with a fixed seed from the records returned (accessed 11 December 2026). The exact queries and the accession numbers of all ten sets are distributed with the benchmark code.

Each of the five smaller sets was manipulated five times in mode R and five times in mode R+RC, and Suina was also manipulated five times in mode R+PI. Because MARS took 1.4–3.0 h per case on the five larger sets, these sets were manipulated once in mode R, and Eutheria and Sarcopterygii also once in mode R+RC. This resulted in 62 empirical cases in total.

### 3.4 Metrics

Each output was compared with the unrotated reference sequences. An output was considered *valid* if every sequence was a rotation of its reference sequence or of the reverse complement of that reference. The evaluation tolerated up to max(3*a* + 2, ⌊0.0005*L*⌋) mismatches at unambiguous positions, where *a* is the number of ambiguous bases and *L* the sequence length. This tolerance was not needed here, because every output sequence of the four tools was an exact rotation of its input sequence or of the reverse complement of that sequence.

*Orientation accuracy* is defined as the fraction of sequences in the modal orientation; by construction, it is at least 0.5. Records deposited on the strand opposite to the majority, as judged by stranded 11-mer sharing with all other records of the set, were counted as reversed before this fraction was computed, so that a tool that kept such a record as deposited was penalized. For the simulated sets, the first base of each sequence in the modal orientation was mapped to its column in the true alignment. The *start error* of a sequence is defined as the circular distance, in columns, from this column to the circular medoid of the columns of all such sequences.

Each output was aligned with MAFFT [4] v7.526 using the FFT-NS-2 strategy with four threads.^2^ The *weighted column entropy* and the alignment length relative to the mean sequence length were computed from this alignment. The weighted column entropy was computed with MstatX [32] (statistic wentropy, gaps included).^3^

The weighted column entropy is the mean over columns of the Shannon entropy of the symbol frequencies, computed with Henikoff sequence weights and normalized by ln min(*K, N*). Here *K* is the number of distinct symbols in the alignment, the gap included, and *N* is the number of sequences. Gaps therefore count as an additional symbol, the values lie between 0 and 1, and lower values are better. For the simulated sets, the *SP score* was also computed. It is defined as the fraction of residue pairs that share a column in the true alignment and also share a column in the MAFFT alignment of the output.

### 3.5 Tools, settings and hardware

Pandia version 2.0.0 (Section 2) was run with default options and four threads. MARS was run with four threads and its default heuristic cyclic edit distance. circuclust v2.0 was run in its clustering mode with four threads. In this mode, the sequences are clustered by circular global alignment on both strands, with a minimum identity set by the user. Each member of a cluster is then rotated and, where needed, reverse-complemented to start at the position that aligns to the start of the centroid of its cluster, which is the longest sequence. Members of different clusters are not placed in a common frame. circuclust has no default minimum identity. It was set to 0.5, the minimum identity of a usable alignment in Pandia (Section 2.6), and, as a sensitivity check, to 0.3; these two settings are referred to below as circuclust-0.5 and circuclust-0.3. The identity of circuclust is computed over all columns of the circular alignment, whereas that of Pandia is computed over the homologous columns only (Section 2.5). The rotation mode of circuclust was not used, because it stopped with an error on inputs of mitogenome length.^4^

anvi-reorient-genomes of anvi’o v9 was run with default settings and four threads. It aligns every genome with minimap2 [25] to a single reference genome and rotates and, where needed, reverse-complements the genome to match the reference. By default, the reference is selected automatically as the genome with the fewest contigs and, among these, the longest; for complete mitogenomes, which consist of one contig each, this is the longest genome of the set. Before the other genomes are reoriented, the start of the reference is moved into a region of the reference that is covered by the alignments of nearly all other genomes. All alignments use the minimap2 preset asm5, which is fixed in anvi’o v9. If minimap2 returns no alignment of any one genome to the reference, anvi’o stops with an error and writes no output for the whole set. Such runs are referred to below as aborted. anvi’o also assigns each genome a status in its final report (Trustworthy, Somewhat OK, Not trustworthy or Failed). Because anvi’o reads one FASTA file per genome, it was run through a wrapper script. This script wrote each input sequence to its own file, listed these files in the table read by anvi’o, skipped the visualization of the alignments and wrote the reoriented genomes in input order under their original headers. A genome that anvi’o did not write as exactly one record was omitted from the output. In the evaluation, an omitted genome was counted as a sequence not in the modal orientation. An aborted run was counted as a failed run: it had no valid output, it was ranked below every run with output, and none of its sequences was counted as correctly oriented.

MARS and circuclust were taken from commits cbf8f59 of the repository lorrainea/mars and 323637a of the repository rcedgar/circuclust, respectively. anvi’o was run from the source tree of its v9 release with minimap2 2.31 (r1302) and SeqKit 2.14.0, which anvi’o calls for the alignments and for the rotations and reverse complements, respectively.^5^ Each run had a time limit of 4 h. The wall time, the CPU time (user plus system time) and the peak memory were recorded for each run. Peak memory is the maximum of the summed resident set size of all processes in the process group of the run (1 MB = 2^20^ bytes).

All runs were performed on a virtual machine with 8 virtual CPUs (Intel Xeon, Cascade Lake) and 29.4 GiB of RAM running Ubuntu 20.04. Each tool, and each circuclust setting, was run in a separate pass over identical seeded inputs, with four threads per job. Pandia was run one job at a time, and the MAFFT evaluations of its outputs followed all timed runs. The other tools were run with two jobs running concurrently. The pass of MARS also contained runs of software that is not evaluated here. In the passes of the other tools, the MAFFT evaluations of finished runs overlapped the runs that were still in progress. Four MARS runs, of the R and R+RC cases of Sarcopterygii, the R+RC case of Eutheria and the R case of Tetrapoda, overlapped additional jobs and were therefore repeated under the same conditions as the other runs; the repeated runs are reported. Their wall times were 2.6–5.6% lower than those of the first runs, and their orientation accuracies were identical. Because the concurrent load differed between and within passes, the wall times and their ratios are indicative.

### 3.6 Further experiments

#### Scaling

Run time and memory were measured on simulated R+RC sets of *n* = 10, 20, 40, 80, 160, 320 and 640 genomes at depth 0.1, with one set per *n*. Pandia, circuclust with both settings and anvi’o were run one job at a time with four threads and a time limit of 8 h. Due to its run time, MARS was run only on the sets of up to 160 genomes, under the same conditions.

#### Deep divergence

To test orientation and start accuracy beyond the depths of the main benchmark, 21 further sets of *n* = 10 genomes were simulated as described in Section 3.1 and manipulated in mode R+RC. Their depths were 0.3 (two sets), 0.4 (three), 0.5 (six), 0.6 (six), 0.8 (two) and 1.0 (two), so that 16 of the 21 sets were deeper than the deepest sets of the main benchmark. Pandia, circuclust-0.5, circuclust-0.3 and anvi’o were run on these sets with one thread; their run times are not reported.

#### Records as deposited

Pandia was also run on the 136 Sarcopterygii records as deposited, without manipulation, with four threads. Its wall time and peak memory were measured with /usr/bin/time -v; here, peak memory is the maximum resident set size reported by this program. The output and the records as deposited were each aligned with MAFFT as described above, and the weighted column entropies and numbers of columns of the two alignments were compared.

#### Held-out simulations

In seed mode, Pandia snaps the start to a nearby base of a graph node shared by the most sequences, with a penalty for bases in short runs of such nodes (Section 2.10). The run length of 4 bp and the penalty of 20 bp of this step were chosen on the 80 simulated cases of the main benchmark. Therefore, these cases do not give an unbiased estimate of the start accuracy. To validate the two parameters on independent data, 80 further cases were simulated with new random seeds and the same design as the simulated cases of the main benchmark (Section 3.1). Pandia, circuclust-0.5, circuclust-0.3 and anvi’o were run on them with four threads (Pandia one job at a time, the other tools two jobs at a time) and a time limit of 4 h, and their outputs were evaluated with the same metrics. MARS was not run on these cases.

## 4 Results

All 568 runs of Pandia, circuclust-0.5, circuclust-0.3 and MARS on the 142 cases of the main benchmark finished within the time limit and returned valid output. In every case, Pandia placed every sequence in a single component, and its report flagged no start. The report noted partial alignments, that is, fractions below 90% aligned to the graph (Section 2.6), for 53 records in 19 cases. There were at most 6 such records per case, in both Sarcopterygii cases. anvi-reorient-genomes completed 103 of its 142 runs. The other 39 runs aborted after 1.8–2.3 s, each with the error that minimap2 had produced no alignments (Section 3.5). They comprised the runs on all simulated sets at depths 0.3 and 0.4, one of the five runs on the R sets with *n* = 10 at depth 0.2, and the runs on the three empirical sets that contain non-mammalian genomes (Animals10, Tetrapoda and Sarcopterygii). These runs were scored as failed. In the 103 completed runs, anvi’o wrote every genome, and all 1,970 genomes were in the correct orientation. Table 3 summarizes the orientation accuracy and the weighted column entropy per group of replicates. The SP scores and start errors on the simulated data and the run times and peak memory of all groups are given in Supplementary Tables S3 and S4, respectively.

**Table 3:** Results per group of replicates (means over replicates). Mode: R, rotation; R+RC, rotation and reverse complement with probability 0.5; R+PI, partial inversions followed by rotation and reverse complement. sim: simulated; *n*: number of genomes; *d*: tree depth; reps: replicates. Orientation accuracy: fraction of sequences in the modal orientation. Entropy: weighted column entropy of the MAFFT alignment (lower is better) of the outputs of Pandia (P), circuclust-0.5 (C), circuclust-0.3 (C3), MARS (M) and anvi’o (A; anvi-reorient-genomes, default settings, reference chosen automatically) and of the raw input (in). For anvi’o, means are over the completed runs; ^†^, some runs of the group aborted; *×*, all runs aborted. SP scores, start errors, wall times and peak memory per group are given in Supplementary Tables S3 and S4.

|  |  |  | orientation accuracy |  |  |  |  | weighted column entropy |  |  |  |  |  |
| group | mode | reps | P | C | C3 | M | A | P | C | C3 | M | A | in |
|---|---|---|---|---|---|---|---|---|---|---|---|---|---|
| sim *n*=10, *d*=0.02 | R | 5 | 1.000 | 1.000 | 1.000 | 1.000 | 1.000 | 0.031 | 0.031 | 0.031 | 0.031 | 0.031 | 0.326 |
| sim *n*=10, *d*=0.05 | R | 5 | 1.000 | 1.000 | 1.000 | 1.000 | 1.000 | 0.069 | 0.069 | 0.069 | 0.069 | 0.070 | 0.347 |
| sim *n*=10, *d*=0.1 | R | 5 | 1.000 | 1.000 | 1.000 | 1.000 | 1.000 | 0.110 | 0.110 | 0.110 | 0.110 | 0.111 | 0.362 |
| sim *n*=10, *d*=0.2 | R | 5 | 1.000 | 1.000 | 1.000 | 1.000 | 1.000<sup>†</sup> | 0.187 | 0.187 | 0.187 | 0.187 | 0.190<sup>†</sup> | 0.367 |
| sim *n*=10, *d*=0.3 | R | 5 | 1.000 | 1.000 | 1.000 | 1.000 | × | 0.220 | 0.220 | 0.220 | 0.220 | × | 0.383 |
| sim *n*=10, *d*=0.4 | R | 5 | 1.000 | 1.000 | 1.000 | 1.000 | × | 0.279 | 0.279 | 0.279 | 0.279 | × | 0.415 |
| sim *n*=10, *d*=0.02 | R+RC | 5 | 1.000 | 1.000 | 1.000 | 0.640 | 1.000 | 0.031 | 0.031 | 0.031 | 0.353 | 0.031 | 0.406 |
| sim *n*=10, *d*=0.05 | R+RC | 5 | 1.000 | 1.000 | 1.000 | 0.600 | 1.000 | 0.060 | 0.060 | 0.060 | 0.366 | 0.060 | 0.411 |
| sim *n*=10, *d*=0.1 | R+RC | 5 | 1.000 | 1.000 | 1.000 | 0.680 | 1.000 | 0.114 | 0.114 | 0.114 | 0.355 | 0.115 | 0.414 |
| sim *n*=10, *d*=0.2 | R+RC | 5 | 1.000 | 1.000 | 1.000 | 0.600 | 1.000 | 0.191 | 0.191 | 0.191 | 0.414 | 0.219 | 0.440 |
| sim *n*=10, *d*=0.3 | R+RC | 5 | 1.000 | 1.000 | 1.000 | 0.620 | × | 0.246 | 0.246 | 0.246 | 0.425 | × | 0.454 |
| sim *n*=10, *d*=0.4 | R+RC | 5 | 1.000 | 1.000 | 1.000 | 0.660 | × | 0.267 | 0.267 | 0.267 | 0.437 | × | 0.461 |
| sim *n*=25, *d*=0.02 | R | 3 | 1.000 | 1.000 | 1.000 | 1.000 | 1.000 | 0.034 | 0.034 | 0.034 | 0.034 | 0.034 | 0.340 |
| sim *n*=25, *d*=0.1 | R | 3 | 1.000 | 1.000 | 1.000 | 1.000 | 1.000 | 0.120 | 0.120 | 0.120 | 0.120 | 0.120 | 0.362 |
| sim *n*=25, *d*=0.3 | R | 3 | 1.000 | 1.000 | 1.000 | 1.000 | × | 0.254 | 0.254 | 0.254 | 0.254 | × | 0.396 |
| sim *n*=25, *d*=0.1 | R+RC | 3 | 1.000 | 1.000 | 1.000 | 0.600 | 1.000 | 0.129 | 0.129 | 0.129 | 0.397 | 0.131 | 0.432 |
| sim *n*=50, *d*=0.02 | R | 2 | 1.000 | 1.000 | 1.000 | 1.000 | 1.000 | 0.034 | 0.034 | 0.034 | 0.034 | 0.034 | 0.352 |
| sim *n*=50, *d*=0.1 | R | 2 | 1.000 | 1.000 | 1.000 | 1.000 | 1.000 | 0.126 | 0.126 | 0.126 | 0.126 | 0.127 | 0.369 |
| sim *n*=50, *d*=0.3 | R | 2 | 1.000 | 1.000 | 1.000 | 1.000 | × | 0.243 | 0.243 | 0.243 | 0.243 | × | 0.377 |
| sim *n*=50, *d*=0.1 | R+RC | 2 | 1.000 | 1.000 | 1.000 | 0.550 | 1.000 | 0.124 | 0.124 | 0.124 | 0.405 | 0.125 | 0.420 |
| Suina | R | 5 | 1.000 | 1.000 | 1.000 | 1.000 | 1.000 | 0.040 | 0.040 | 0.040 | 0.040 | 0.040 | 0.288 |
| Suina | R+RC | 5 | 1.000 | 1.000 | 1.000 | 0.700 | 1.000 | 0.040 | 0.040 | 0.040 | 0.335 | 0.040 | 0.360 |
| Suina | R+PI | 5 | 1.000 | 1.000 | 1.000 | 0.675 | 1.000 | 0.147 | 0.146 | 0.146 | 0.359 | 0.147 | 0.358 |
| Apes6 | R | 5 | 1.000 | 1.000 | 1.000 | 1.000 | 1.000 | 0.077 | 0.077 | 0.077 | 0.077 | 0.077 | 0.325 |
| Apes6 | R+RC | 5 | 1.000 | 1.000 | 1.000 | 0.733 | 1.000 | 0.077 | 0.077 | 0.077 | 0.292 | 0.077 | 0.372 |
| Animals10 | R | 5 | 1.000 | 1.000 | 1.000 | 0.900 | × | 0.310 | 0.310 | 0.310 | 0.399 | × | 0.455 |
| Animals10 | R+RC | 5 | 1.000 | 1.000 | 1.000 | 0.620 | × | 0.310 | 0.311 | 0.311 | 0.473 | × | 0.478 |
| Hominoidea | R | 5 | 1.000 | 1.000 | 1.000 | 1.000 | 1.000 | 0.106 | 0.106 | 0.106 | 0.106 | 0.106 | 0.325 |
| Hominoidea | R+RC | 5 | 1.000 | 1.000 | 1.000 | 0.678 | 1.000 | 0.106 | 0.106 | 0.106 | 0.309 | 0.106 | 0.344 |
| Mammals22 | R | 5 | 1.000 | 1.000 | 1.000 | 1.000 | 1.000 | 0.196 | 0.196 | 0.196 | 0.196 | 0.199 | 0.329 |
| Mammals22 | R+RC | 5 | 1.000 | 1.000 | 1.000 | 0.618 | 1.000 | 0.196 | 0.196 | 0.196 | 0.356 | 0.196 | 0.363 |
| Mammalia | R | 1 | 1.000 | 1.000 | 1.000 | 0.973 | 1.000 | 0.184 | 0.187 | 0.187 | 0.252 | 0.198 | 0.271 |
| Eutheria | R | 1 | 1.000 | 1.000 | 1.000 | 1.000 | 1.000 | 0.149 | 0.148 | 0.148 | 0.155 | 0.149 | 0.227 |
| Eutheria | R+RC | 1 | 1.000 | 1.000 | 1.000 | 0.513 | 1.000 | 0.149 | 0.149 | 0.149 | 0.250 | 0.148 | 0.245 |
| Tetrapoda | R | 1 | 1.000 | 1.000 | 1.000 | 1.000 | × | 0.179 | 0.186 | 0.176 | 0.185 | × | 0.224 |
| Haplorrhini | R | 1 | 1.000 | 1.000 | 1.000 | 1.000 | 1.000 | 0.141 | 0.141 | 0.141 | 0.141 | 0.140 | 0.268 |
| Sarcopterygii | R | 1 | 1.000 | 1.000 | 1.000 | 0.985 | × | 0.176 | 0.208 | 0.175 | 0.197 | × | 0.200 |
| Sarcopterygii | R+RC | 1 | 1.000 | 0.949 | 1.000 | 0.500 | × | 0.179 | 0.215 | 0.176 | 0.220 | × | 0.205 |

### 4.1 Simulated data

When the sequences were only rotated, Pandia, circuclust with both settings and MARS reached an orientation accuracy of 1.0 in all 45 R cases (Fig. 2, left, for *n* = 10). The SP scores of these tools were nearly identical and, for *n* = 10, decreased with depth from 0.999 at depth 0.02 to 0.941 at depth 0.4. The raw input, by comparison, had SP scores of 0.64–0.73 (group means over all R groups). anvi-reorient-genomes aborted on every set at depths 0.3 and 0.4 and on one R set at depth 0.2, that is, in 16 of the 45 R cases and in 10 of the 35 R+RC cases. In the cases in which it completed, it oriented every sequence correctly, and its SP scores differed from those of Pandia by at most 0.0030 per R case.

**Figure 2:**
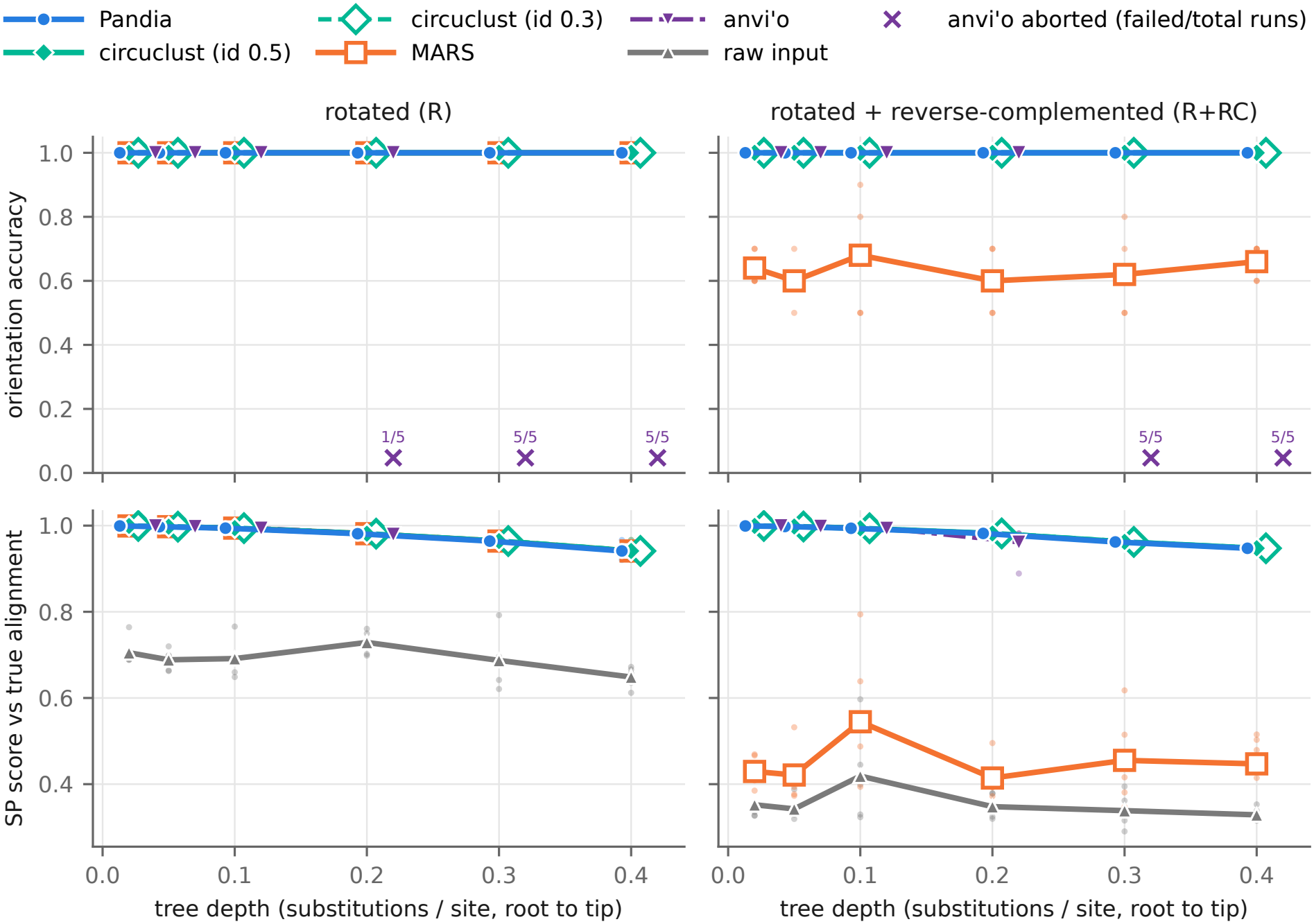
Simulated mitogenomes (*n* = 10, five replicates per depth). Top: orientation accuracy. Bottom: SP score of the MAFFT alignment of the output against the true alignment. Both are shown as a function of tree depth (root-to-tip substitutions per site). Left: rotated sequences (R). Right: rotated sequences, each reverse-complemented with probability 0.5 (R+RC). Lines join replicate means; faint dots are single replicates. The series are offset slightly along the *x* axis so that coinciding lines remain visible. The two circuclust settings are labeled by their minimum identity (id); circuclust-0.3 is drawn as a dashed line with hollow diamonds, and anvi’o as a dash-dot line with downward triangles. The values of anvi’o are means over its completed runs. Crosses at the bottom of the upper panels mark depths at which anvi’o runs aborted and are labeled with the number of aborted runs out of the five replicates. In the left panels, the lines of all tools nearly coincide; in the right panels, those of Pandia, circuclust and anvi’o do so, except for the lower SP score of anvi’o at depth 0.2. Raw input: the manipulated input aligned without processing.

When about half of the sequences were also reverse-complemented (R+RC; Fig. 2, right), Pandia and circuclust with both settings oriented every sequence correctly in all 35 cases, and anvi’o did so in the 25 cases in which it completed. The SP scores of Pandia (0.947–0.999 per group) were within 0.007 of those on the R sets of the same depth and *n*, which were simulated separately. MARS, however, returned every sequence on its input strand (all 2,850 sequences of the 142 cases), meaning that its orientation accuracy equaled that of the input. In the simulated R+RC cases, MARS reached an orientation accuracy of 0.50–0.90 per case. Its SP scores were 0.41–0.54 as group means (0.32–0.79 per case), compared with 0.33–0.42 (0.29–0.60 per case) for the raw input. On every simulated case, circuclust-0.5 and circuclust-0.3 returned outputs with the same SP score and start error.

Pandia started the sequences at nearly the same homologous column. Its mean start error per case was at most 3.0 columns and was 0 in 79 of the 80 simulated cases; in all 80 cases, every sequence started within 10 columns of the medoid start column. The mean start error of circuclust was 0 in 67 cases and at most 6.6 columns, in a replicate with *n* = 25 at depth 0.3. With circuclust, every sequence started within 10 columns of the medoid start column in 76 cases, and 99.1% of all sequences did so. The starts of anvi’o were less consistent. Its mean start error per case had a median of 2.1 columns and was 0 in 14 of the 54 simulated cases in which it completed. Every sequence started within 10 columns of the medoid start column in 28 of these cases, and 85.0% of all sequences did so (98.8% within 100 columns). The largest mean start error of anvi’o, 910.7 columns, occurred in an R+RC replicate with *n* = 10 at depth 0.2, in which its SP score was 0.093 lower than that of Pandia. The status that anvi’o reported for each genome agreed only in part with the start error: 769 of the 882 genomes with the status Trustworthy (87.2%), 9 of the 30 with Somewhat OK and none of the 3 with Not trustworthy started within 10 columns of the medoid start column. In the simulated R+RC cases, the MAFFT alignments of the Pandia and circuclust outputs, the MARS output and the raw input were, on average, 1.09, 1.54 and 1.99 times as long as the mean sequence, respectively. Overall, the tools gave nearly identical SP scores on rotated input, and all tools except MARS corrected the orientation of reverse-complemented sequences. anvi’o, however, aborted on every set deeper than 0.2 and started the sequences less consistently than Pandia and circuclust.

### 4.2 Empirical data

Figure 3 shows the weighted column entropy of the outputs of Pandia, circuclust, MARS and anvi-reorient-genomes and of the raw input for every group of empirical cases. On each group except two, the mean entropy of the Pandia output was lower than that of every other tool or exceeded it by at most 6.1 *×* 10^−4^ (anvi’o on Haplorrhini). The exceptions were Tetrapoda and Sarcopterygii under R+RC, on which the output of circuclust-0.3 had an entropy lower by 0.0022 (0.176 versus 0.179; see below). With rotation only (R), Pandia and MARS tied on Suina, Apes6, Hominoidea, Mammals22 and Haplorrhini, where their entropies differed by at most 4.4 *×* 10^−4^ per case. Pandia had lower entropy than MARS on Animals10 (0.310 versus 0.399), Mammalia (0.184 versus 0.252), Sarcopterygii (0.176 versus 0.197), Tetrapoda (0.179 versus 0.185) and Eutheria (0.149 versus 0.155). The first three of these sets contain records that the evaluation judged to be deposited on the minority strand (1 of 10, 3 of 111 and 2 of 136 records, respectively), among them the RefSeq records NC_040161.1 (Animals10) and NC_063946.1 (Mammalia). Pandia and circuclust reverse-complemented these records, as did anvi’o on Mammalia, the only one of the three sets on which it completed, whereas MARS kept them as deposited. Table 3 further shows that, under R+RC and R+PI, the entropy of the MARS output was closer to that of the raw input than to that of the Pandia output in every group.

**Figure 3:**
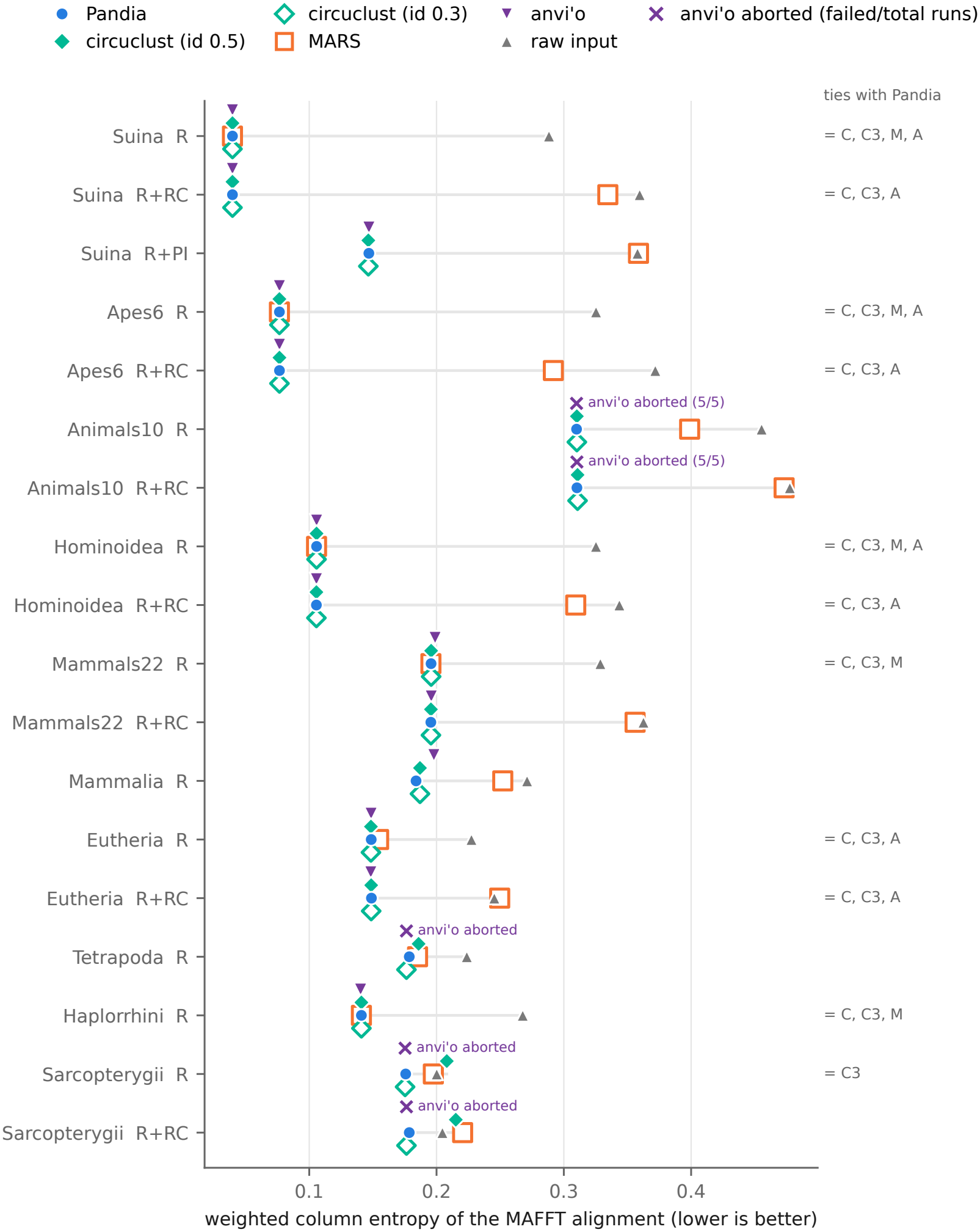
Empirical mitogenome sets. Weighted column entropy (lower is better) of the MAFFT alignment of the Pandia, circuclust, MARS and anvi’o outputs and of the raw input, per dataset and manipulation (rotated, R; rotated + RC, R+RC; partial inversion, R+PI). Values are means over replicates (five for the five smaller sets, one for the five larger ones). The markers of circuclust-0.5 (id 0.5; filled diamonds) and circuclust-0.3 (id 0.3; hollow diamonds) are drawn slightly above and below the row, respectively, and the downward triangles of anvi’o above those of circuclust-0.5. A cross marks a group in which every anvi’o run aborted, with the number of aborted runs out of the replicates for groups of five. The letters at right list the tools that tied with Pandia in every replicate of the group (C, circuclust-0.5; C3, circuclust-0.3; M, MARS; A, anvi’o).

anvi’o aborted in all 13 cases of Animals10, Tetrapoda and Sarcopterygii, the three sets that contain genomes of non-mammalian vertebrates. On the other 49 empirical cases, it oriented every genome correctly, and the entropy of its output was within 6.1 *×* 10^−4^ of that of the Pandia output in every group except Mammalia (0.198 versus 0.184) and Mammals22 under R (0.199 versus 0.196). circuclust-0.5 split two of the five larger sets into two clusters each. It formed clusters of 103 and 20 genomes on Tetrapoda and of 129 and 7 genomes in both Sarcopterygii cases. The smaller clusters consisted mostly of snakes and amphibians. Since members of different clusters are not placed in a common frame, the entropy of the circuclust-0.5 output was higher than that of the Pandia output in these cases: 0.186 versus 0.179 on Tetrapoda, and 0.208 versus 0.176 on Sarcopterygii under R. On Sarcopterygii under R+RC, the seven genomes of the smaller cluster were also left on the minority strand (orientation accuracy 0.949), and the entropy was 0.215 versus 0.179. In both Sarcopterygii cases, the circuclust-0.5 output therefore aligned worse than the raw input (0.200 and 0.205, respectively). With a minimum identity of 0.3, circuclust placed all genomes of every case in one cluster. Its entropies in these three cases were then 0.176, 0.175 and 0.176, lower than those of Pandia by 0.0022 on Tetrapoda and on Sarcopterygii under R+RC and by 4.7 *×* 10^−4^ on Sarcopterygii under R.

Reverse complements changed the entropy of the Pandia output little. Under R+RC, the entropy was within 0.0028 of the value under R on every set run in both modes, with the largest difference on Sarcopterygii (0.179 versus 0.176); on the other sets, it was within 3 *×* 10^−4^. Partial inversions, by contrast, raised the entropy of all outputs. On Suina under R+PI, the entropy of the Pandia output was 0.147, compared with 0.040 under R, and that of the circuclust output was 0.146 with both settings and that of anvi’o 0.147. Pandia rotates and reverse-complements only whole sequences, so inverted segments remain in its output; however, it reports them as possible partial inversions. In the five Suina R+PI runs, it flagged 23 sequences, including all 21 that carried inversions. In five of the flagged sequences, the path in the graph did not visit the backbone node that contained the start, and the start was extrapolated over 194–1,238 bp from the nearest shared node (Section 2.10).

Pandia also flagged NC_040161.1, the mitogenome of Steller’s sea cow (*Hydrodamalis gigas*), as a possible partial inversion of 750–1,000 bp in each of the ten Animals10 runs under R and R+RC, in which no inversions had been introduced. Over the ten cases, the flagged windows lay within record positions 15,301–16,300, in the ND4 gene. The record annotates this 1.38-kb gene on the strand opposite to all other heavy-strand genes, and the gene matches dugong ND4 only in that orientation, whereas ND4, ND4L and ND5 lie on the same strand in the dugong, manatee and elephant mitogenomes. Only the central 750–1,000 bp of the gene were reported, because the four closest relatives of this genome in the set (pig, mink, horse and elephant, at a Mash distance of about 0.2) share few *k*-mers with the ends of the gene.

The start and orientation checks flagged no sequence in the main benchmark, and every start could be checked. The offsets estimated by the start check were at most 56 bp in absolute value, well below the threshold of 250 bp.

### 4.3 Per-case comparison

In each case, Pandia was compared with each other tool, and pairs of the other tools were compared by the same rule. The better tool was decided by orientation accuracy and, if that was equal, by weighted column entropy, with differences of at most 5 *×* 10^−4^ counted as ties. This threshold is a convention of this study. A tool whose run aborted lost the comparison.

Pandia was better than MARS in 76 of the 142 cases and tied in the other 66; MARS was better in none. Orientation decided 74 of the 76 cases won by Pandia: all 62 R+RC cases, the 5 R+PI cases and the 7 empirical R cases that contain minority-strand records. The other two, the R cases of Eutheria and Tetrapoda, were decided by entropy. The 66 ties were the 45 simulated and 21 empirical R cases in which both tools oriented all sequences alike.

Pandia and circuclust tied in most cases. Against circuclust-0.5, Pandia was better in 10 cases, worse in 5 and tied in 127. Three of its wins were the cases in which circuclust-0.5 split the set into two clusters, the R case of Tetrapoda and both Sarcopterygii cases. Against circuclust-0.3, Pandia was better in 7 cases, worse in 7 and tied in 128. In every other case decided, the entropies differed by at most 0.0031, on Mammalia, which Pandia won against both settings (0.184 versus 0.187). In all remaining cases except two, which are described at the end of this paragraph, they differed by at most 0.0015. Most of these cases were replicates of Animals10, of which Pandia won five and circuclust two with either setting. With either setting, Pandia also won one Mammals22 R+RC replicate, by 5.8 *×* 10^−4^, and circuclust won two of the five Suina R+PI replicates and one simulated R+RC replicate at depth 0.4. In addition, circuclust-0.3 won the R case of Tetrapoda and the R+RC case of Sarcopterygii, two of the cases in which circuclust-0.5 had formed two clusters, by 0.0022 each (0.176 versus 0.179).

Against anvi-reorient-genomes, Pandia was better in 65 cases, worse in 2 and tied in 75. Of its wins, 39 were the cases in which anvi’o aborted and 26 were decided by entropy: 21 simulated cases, among them the R+RC replicate with the largest start error of anvi’o (0.196 versus 0.330), and five empirical cases, with the largest difference on a Mammals22 R replicate (0.196 versus 0.211). anvi’o won the R case of Haplorrhini and one Suina R+PI replicate, by at most 0.0011. Against circuclust-0.3, anvi’o was better in 1 case (the R case of Haplorrhini), worse in 67 and tied in 74. Against MARS, it was better in 54 cases, 52 of them decided by orientation, and worse in 50, of which 39 were its aborted runs and 11 were decided by entropy; the other 38 cases were ties.

On the simulated R cases, the SP scores of the outputs of Pandia, circuclust and MARS differed by at most 4.9 *×* 10^−4^ per case. On the R+RC cases, those of Pandia and circuclust, whose two settings gave the same SP scores, differed by at most 9.7 *×* 10^−4^, whereas MARS scored 0.32–0.79. In the 54 simulated cases in which anvi’o completed, its SP score was lower than that of Pandia in 41, higher in 3 and equal in 10.

Reverse-complemented input can make the MARS output harder to align than the raw input. In 12 of the 67 cases with reverse complements, the MAFFT alignment of the MARS output had a higher weighted column entropy than that of the input. These included the R+RC cases of Eutheria (0.250 versus 0.245) and Sarcopterygii (0.220 versus 0.205), in which 49% and 50% of the genomes, respectively, remained on the minority strand. The remaining cases were three of the five Suina R+PI replicates, two of the five Suina R+RC replicates and, all under R+RC, one replicate each of Animals10, Mammals22 and three simulated groups. The outputs of Pandia and circuclust-0.3, and those of anvi’o in the cases in which it completed, never aligned worse than the raw input.

### 4.4 Held-out simulations

On the 80 held-out cases (Section 3.6; per-group results in Supplementary Table S5), Pandia oriented every sequence correctly in all 80 cases. Its mean start error per case was at most 1.5 columns and was 0 in 77 of the 80 cases, compared with at most 3.0 columns and 0 in 79 cases on the simulated cases of the main benchmark. Every sequence started within 10 columns of the medoid start column. The SP scores of Pandia were 0.941–0.999 per group. circuclust-0.5 and circuclust-0.3 also oriented every sequence correctly in all 80 cases, and their mean start error per case was at most 9.9 columns. In the per-case comparison, Pandia was better than circuclust-0.5 in one case, worse in one and tied in 78, with the same result against circuclust-0.3. The start accuracy of Pandia on the held-out cases was therefore similar to that on the simulated cases of the main benchmark, on which the parameters of its start snapping had been chosen.

anvi-reorient-genomes aborted in 27 of the 80 held-out cases: in two of the five R cases with *n* = 10 at depth 0.2 and in all cases at depths 0.3 and 0.4. In 3 of the 53 cases in which it completed, all with *n* = 10 at depth 0.2, anvi’o reported 4 genomes as Failed and did not write them; every genome that it wrote was in the correct orientation. Its mean start error per case was at most 155.2 columns and was 0 in 10 of the 53 cases, and 85.4% of the sequences started within 10 columns of the medoid start column. Pandia was better than anvi’o in 46 cases, of which 27 were the aborted runs of anvi’o, 3 were decided by orientation because of the omitted genomes and 16 by entropy; anvi’o was better in none, and the other 34 cases were ties.

### 4.5 Deep divergence

At depths of 0.3–1.0, Pandia oriented every sequence correctly, and its start errors grew from depth 0.5 on (Supplementary Figure S1). On the 21 deep R+RC sets with *n* = 10 (Section 3.6), Pandia placed all sequences in a single component in 11 cases, all at depths of at most 0.5, and formed two to five components in the 10 cases at depths 0.6–1.0. It reached an orientation accuracy of 1.0 in all 21 cases. Its mean start error was at most 5 columns in 15 cases. The exceptions were one set at depth 0.5 (mean 9.3 columns, maximum 31 columns), three at depth 0.6 (mean 5.3–13.8, maximum 37–53), one at depth 0.8 (mean 29.8, maximum 108) and one at depth 1.0 (mean 54.5, maximum 132). circuclust-0.5 reached an orientation accuracy of 1.0 in 19 cases and circuclust-0.3 in all 21 cases. circuclust-0.5 split one set at depth 0.8 and one at depth 1.0 into two clusters and the other set at depth 1.0 into four clusters; on the latter two sets, its orientation accuracy was 0.9 and 0.6, respectively. With either setting, the mean start error of circuclust was at most 5 columns in 18 cases. It reached 2,346.8 and 2,213.5 columns with circuclust-0.5 on the sets split into two clusters at depth 0.8 and into four clusters at depth 1.0, compared with 71.6 and 13.5 columns with circuclust-0.3, which formed a single cluster on every set. anvi-reorient-genomes aborted on all 21 sets, with the same error as in the main benchmark.

### 4.6 Records as deposited

Pandia processed the 136 Sarcopterygii records as deposited, without manipulation, in 20.1 s with four threads and with a peak memory of 252 MB (measured with /usr/bin/time). It placed all 136 records in a single component. The two minority-strand records (MW551526.1 and OL677847.1) were reverse-complemented, and the report flagged no start and no partial inversion but noted partial alignments for 6 records. The MAFFT alignment of the output had a weighted column entropy of 0.175 and 32,678 columns, whereas that of the records as deposited had an entropy of 0.189 and 42,687 columns.

### 4.7 Run time and memory

Because the tools ran under different concurrent loads (Section 3.5), the following comparisons of wall time are indicative. Pandia had the lowest wall time in 132 of the 142 cases. circuclust-0.5 was faster in three simulated cases, in which it needed 0.80–0.93 times the wall time of Pandia, and circuclust-0.3 in two of them. anvi-reorient-genomes stopped earlier in eight cases, all of which it aborted after about 2 s; one case falls in both groups. The per-case ratio of circuclust-0.5 to Pandia wall time had a median of 3.9, an interquartile range of 2.1–5.3 and a range of 0.8–20.0. For circuclust-0.3, these values were 3.9, 2.1–5.4 and 0.8–20.3, respectively. Over the 103 cases in which anvi’o completed, they were 6.0, 4.8–7.3 and 2.7–9.4. The ratio of MARS to Pandia wall time had a median of 192, an interquartile range of 144–242 and a range of 110–614, with the maximum on the R case of Haplorrhini. Summed over all cases, Pandia took 4.4 min of wall time (8.2 min CPU), whereas circuclust-0.5 and circuclust-0.3 each took 19.3 min (40.1 and 40.3 min CPU, respectively), anvi’o took 14.3 min (18.5 min CPU), of which its completed runs took 13.1 min, and MARS took 24.7 h (31.9 h CPU).

On sets of up to 50 genomes, Pandia needed 0.5–4.3 s per case, and anvi’o needed 3.2–20.1 s when it completed. On the five larger sets (111–136 genomes), Pandia took 8.4–21.7 s per case, compared with 38.7–124.7 s for circuclust-0.5, 39.0–124.0 s for circuclust-0.3, 29.8–47.9 s for anvi’o on the four cases in which it completed and 5,160–10,961 s for MARS. Pandia took 8.4 s on the 134 Haplorrhini genomes and 21.2–21.7 s on the 136 more divergent Sarcopterygii genomes. On the same sets, circuclust took 42.5–44.1 s and 116.8–122.8 s, respectively.

Pandia also used less memory than the other tools in all 142 cases. On the 135 cases with at most 50 genomes, its peak memory was 23–62 MB, compared with 36–1,598 MB for circuclust (both settings), 334–521 MB for anvi’o and 1,066–2,051 MB for MARS. On the seven cases of the five larger sets, it was 125–295 MB, compared with 1,111–2,810 MB for circuclust, 350–378 MB for anvi’o (four completed cases) and 1,260–2,920 MB for MARS. The per-case ratio of the peak memory of circuclust to that of Pandia had a median of 8.4 for both circuclust-0.5 and circuclust-0.3; for anvi’o (completed runs), it was 12.4, and for MARS, 41.4.

### 4.8 Scaling

Figure 4 shows the wall time and peak memory of the tools on simulated R+RC sets of *n* = 10 to 640 genomes at depth 0.1. The wall time of Pandia grew slightly less than linearly with *n*, and Pandia was the fastest tool on every set. On these sets, Pandia took 1.0, 1.4, 2.5, 4.7, 8.5, 17.9 and 35.5 s, circuclust-0.5 took 8.0, 8.4, 6.7, 8.2, 31.3, 81.2 and 178.3 s, circuclust-0.3 took 8.2, 8.3, 6.7, 7.9, 30.6, 80.9 and 174.8 s, and anvi-reorient-genomes took 4.9, 8.5, 14.7, 30.1, 56.0, 106.6 and 211.2 s. MARS took 143, 376, 989, 2,355 and 6,047 s for *n* = 10 to 160. Fitted on a log–log scale over all *n*, wall time grew as *n*^0.88^ for Pandia, as *n*^0.79^ and *n*^0.78^ for circuclust-0.5 and circuclust-0.3, respectively, as *n*^0.91^ for anvi’o and as *n*^1.34^ for MARS. The wall time of circuclust changed little from *n* = 10 to 80 and rose steeply thereafter. The ratio of circuclust-0.5 to Pandia wall time was 7.8 at *n* = 10 and 5.0 at *n* = 640, with a minimum of 1.7 at *n* = 80, and that of circuclust-0.3 was 8.1 and 4.9, with a minimum of 1.7 at *n* = 80. That of anvi’o was 4.8 at *n* = 10 and 5.9 at *n* = 640, and that of MARS rose from 140 at *n* = 10 to 712 at *n* = 160. Pandia needed 0.05–0.10 s per genome. The peak memory of Pandia rose from 29 MB at *n* = 10 to 515 MB at *n* = 640, and that of circuclust varied between 221 and 1,395 MB with both settings. The peak memory of anvi’o was nearly constant at 359–394 MB; it exceeded that of Pandia up to *n* = 320 (383 versus 260 MB) but not at *n* = 640. The peak memory of MARS was 1,338–2,022 MB, with no monotone trend in *n*.

**Figure 4:**
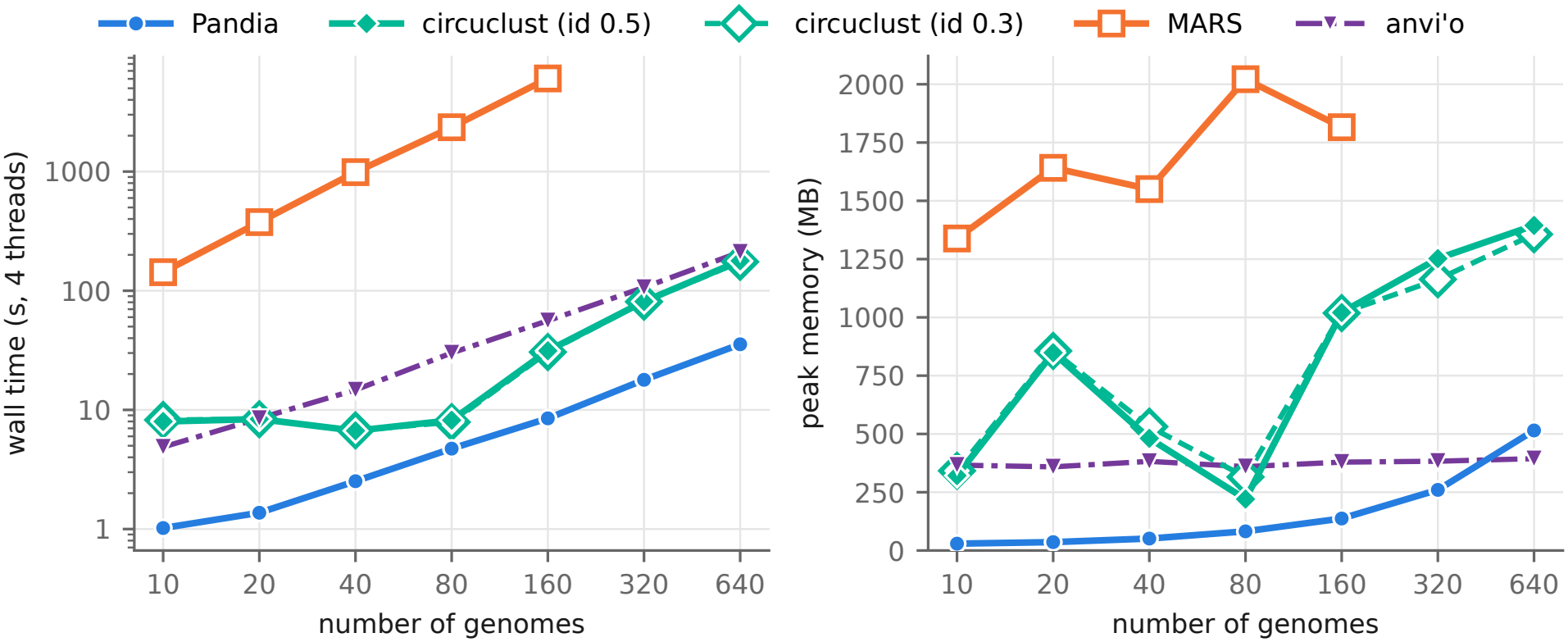
Wall time (left, log scale) and peak memory (right) of Pandia, circuclust-0.5 (id 0.5), circuclust-0.3 (id 0.3), MARS and anvi’o (dash-dot line, downward triangles) on simulated rotated and reverse-complemented sets (R+RC) of 10–640 genomes at depth 0.1, run one job at a time with four threads. MARS was run on the sets of up to 160 genomes. The *x* axis is on a log_2_ scale.

On all seven sets, Pandia oriented every sequence correctly, placed all sequences in a single component and reported no partial alignment and no start flag. Every sequence started within 10 columns of the medoid start column, and the SP scores were 0.991–0.995. circuclust with both settings also oriented every sequence correctly (SP 0.991–0.995), and every sequence started within 10 columns of the medoid start column except at *n* = 160, where 90.6% did so. anvi’o oriented every sequence correctly (SP 0.990–0.995) and gave all 1,270 genomes the status Trustworthy, but only 22.5–90.0% of the sequences per set started within 10 columns of the medoid start column. MARS oriented 51–80% of the sequences correctly (SP 0.42–0.64).

## 5 Discussion

On the 142 benchmark cases, Pandia oriented every sequence correctly. Its output was never ranked below that of MARS, aligned as well as that of circuclust, apart from small differences, whenever circuclust formed a single cluster, and was ranked at least as high as that of anvi-reorient-genomes in 101 of the 103 cases that anvi’o completed. Pandia also used less memory than the other tools in every case and less time in every case in which they produced an output, except three simulated cases in which circuclust was slightly faster. These results follow from the design of Pandia. Its guide tree is built from canonical *k*-mers of the circularized sequences, so the tree does not depend on where a record starts or on which strand it is given. Between the anchors taken from its pairwise alignments, each genome is aligned to the variation graph, which holds the variation of all genomes added before it to the same component, not only that of its closest relatives. One start position is then projected through the nodes that the paths share onto every sequence, giving both its cut position and its strand.

MARS does not change the orientation of its input, which must already be on one strand. On rotated input without minority-strand records, it tied with Pandia in 66 of 68 cases. The differences on reverse-complemented input are therefore most likely due to orientation rather than to the rotations that MARS chose. On the four test sets of the earlier graph-based tools [2, 17], Suina, Apes6, Animals10 and Mammals22, including their reverse-complemented versions, Pandia oriented every genome correctly and took at most 2.3 s per case. These tools often failed on divergent sets because of the circularization and pruning of their graphs in vg; Pandia builds its graph itself and needs neither step (Section 2.4).

Of the other tools, circuclust gave results most similar to those of Pandia. Both orient sequences without a user-chosen reference, but they differ in what a genome is aligned to. circuclust aligns every member of a cluster to its centroid, the longest sequence, whereas Pandia aligns each genome to its closest relatives already placed and then to the graph. At a minimum identity of 0.5, genomes mostly of snakes and amphibians did not reach this identity to the centroid and formed separate clusters, which circuclust-0.5 did not place in a common frame (Section 4.2). In the Sarcopterygii case with reverse complements, the seven genomes of the smaller cluster also remained on the minority strand. At 0.3, circuclust formed one cluster in every case, oriented every sequence correctly and tied with Pandia in 128 of the 142 cases; in the other 14 cases, the entropies of the two outputs differed by at most 0.0031. A suitable minimum identity for circuclust therefore depends on the divergence of the set and must be chosen by the user. Pandia also requires an identity of at least 0.5, and an aligned fraction of at least 0.5, for a usable alignment. However, its identity is computed over the homologous columns of the alignment only (Section 2.5), and the threshold applies to the alignment of a sequence to its closest placed relatives, not to the centroid of a cluster. With these thresholds, Pandia placed all sequences of every case of the main benchmark in a single component. circuclust reports the strand and identity of each member relative to its centroid, but no independent check of the start or the orientation and no screen for partial inversions.

anvi’o also requires no user-chosen reference, because it selects its reference automatically. It oriented correctly every genome that it wrote, and on closely related genomes its output aligned nearly as well as that of Pandia. Of the 103 cases that it completed, it tied with Pandia in 75, was ranked higher in 2, by entropy differences of at most 0.0011, and was ranked lower in 26. Its start positions, however, were less precise. On the 54 simulated cases that it completed, its mean start error per case had a median of 2.1 columns and a maximum of 910.7 columns, and 85.0% of its sequences started within 10 columns of the medoid start column, compared with all sequences for Pandia; the SP score of Pandia was higher in 41 of these cases and lower in 3. Genomes that anvi’o rated as less reliable more often had displaced starts, but a rating of Trustworthy did not ensure a precise start. In these cases, 769 of the 882 genomes rated Trustworthy started within 10 columns of the medoid start column, compared with 9 of the 30 rated Somewhat OK and none of the 3 rated Not trustworthy; on the scaling sets, all 1,270 genomes were rated Trustworthy, but only 895 of them started within 10 columns. The main limitation of anvi’o on these data was that it aborted in 39 of the 142 cases. These were all cases of the three empirical sets that include non-mammalian genomes (Animals10, Tetrapoda and Sarcopterygii), all simulated sets at depths of 0.3 and 0.4, and one of the five sets of 10 genomes in mode R at depth 0.2; anvi’o also aborted on 27 of the 80 held-out cases. All of these runs stopped with the same error, which follows from how anvi’o finds the start of its reference. It aligns every other genome to the reference with minimap2 [25] using the preset asm5, which the minimap2 manual recommends only for sequences whose average divergence is far below 5% and which cannot be changed in anvi’o v9; if a single genome yields no alignment, anvi’o writes no output for the whole set (Section 3.5). Pandia, in contrast, aligns each genome to its closest relatives already placed and to the graph that contains them, so that a divergent genome is reached through intermediate relatives rather than aligned directly to one reference, and a genome without a usable alignment starts a separate component of the graph instead of stopping the run (Section 2.9). Since anvi’o completed every empirical set confined to mammals, it is an alternative for sets of closely related genomes, whereas on sets that span more distant lineages, a single genome without an alignment to the reference can stop the run.

On the 142 benchmark cases, Pandia also used less memory than the other tools and was faster in most cases. Its wall time was lower than that of MARS in all cases, by a median factor of 192, and lower than that of circuclust-0.5 in 139 and that of circuclust-0.3 in 140 of the 142 cases, by a median factor of 3.9 with either setting. In the three other cases, all simulated, circuclust-0.5 needed 0.80–0.93 times the wall time of Pandia. The wall time of Pandia was also lower than that of anvi’o in all 103 cases that anvi’o completed, by a median factor of 6.0; anvi’o was faster only in eight of its aborted runs, which stopped after 1.8–2.3 s. On the scaling sets of 10–640 genomes at depth 0.1, which anvi’o completed, the ratio to the wall time of Pandia was 1.7–8.1 for circuclust with either setting and 4.8–6.6 for anvi’o (Section 4.8); on the largest of these sets, of 640 genomes, however, the peak memory of Pandia exceeded that of anvi’o (515 versus 394 MB). Summed over all cases, Pandia took 4.4 min, compared with 19.3 min for each circuclust setting, 14.3 min for anvi’o, including its aborted runs, and 24.7 h for MARS. The peak memory of Pandia was at most 295 MB, whereas circuclust used up to 2,810 MB, anvi’o up to 521 MB and MARS up to 2,920 MB. Because the tools were run in separate passes under different concurrent loads, these ratios are indicative (Section 3.5).

The weighted column entropy measures how well the output aligns, not whether each start is correct. Differences of about 10^−3^, such as those that decided most cases between Pandia and circuclust, are small compared with those caused by misoriented sequences or split clusters, and they should not be read as differences in accuracy. The tie threshold of 5 *×* 10^−4^ is a convention of this study. On the simulated data, where the true alignment is known, the SP scores of Pandia and circuclust differed by less than 0.001 per case, and their mean start errors per case were at most 3.0 and 6.6 columns, respectively.

When a conserved anchor is known, anchor-based rotation is a fast alternative. With the 21-bp anchor that Durbin et al. [10] used for mammalian mitogenomes, and after ambiguity codes had been replaced by N, rotate oriented on average 99.2% of the genomes of each empirical case consistently and started them at the anchor (Supplementary Section S1). rotate took at most 0.47 s per case, compared with at most 21.7 s for Pandia, which oriented every genome correctly; these timings were measured in different passes and are indicative. The limitations of this approach lie in the anchor. In the simulated sets, the rates of the anchor sites were drawn from the same distribution as those of all other sites, and genomes without exactly one anchor hit were removed from the output of rotate. With up to four mismatches, rotate retained 96.4% of the genomes at a depth of 0.02 and 33.0% at a depth of 0.4. Without mismatches, it retained 66.1% and 0%, respectively. In addition, rotate deletes IUPAC ambiguity codes, which occurred in 77 of the 639 distinct empirical records (the ten sets contain 683 records, some of which occur in more than one set). Pandia requires no anchor, annotation or reference, keeps every input sequence, and changes only its start and strand; it can therefore be applied to sets of circular genomes for which no conserved anchor is known.

## Limitations

Run time increases with the number of genomes and with the size of the graph. Each sequence is aligned to four placed relatives, or to eight after a retry, so the number of pairwise alignments grows linearly with the number of genomes. The partial-order alignment between anchors, however, covers every branch of the graph between two anchors, and the graph grows with the variation of the genomes added to it. The *k*-mer distances are computed for all pairs of sequences, and the neighbor-joining tree takes time cubic in their number, so these steps will dominate for large sets. On the simulated sets at depth 0.1, the run time of Pandia grew from 1.0 s for 10 genomes to 35.5 s for 640 genomes, approximately as *n*^0.88^ (Section 4.8). Memory also grows with the graph, which holds one node per base until it is compacted, but it was not limiting on these data. The peak memory of Pandia was 23–295 MB in the main benchmark, with the highest values on the Tetrapoda and Sarcopterygii sets, and 515 MB on the simulated set of 640 genomes. On the 136 Sarcopterygii records as deposited, Pandia took 20.1 s with a peak memory of 252 MB (Section 4.6).

Sequences with 50–90% of their length aligned to the graph are added, and the report notes them as partial alignments; the main benchmark had 53 such records in 19 cases. A stretch between two anchors that has no path through its band, or whose band exceeds 5 *×* 10^7^ dynamic-programming cells, is left unaligned (Section 2.7). This bounds the run time, but the bases of such a stretch are added to the graph as new nodes, even where they are homologous to bases already in the graph. A sequence without a usable alignment starts a separate component, whose start is tied to the common start only by *k*-mer voting and is therefore less reliable (Section 2.9). Because components never merge, a component formed early in the progressive order remains separate even if later sequences are related to both it and the reference component. Where the path of a sequence does not visit the backbone node that contains the start, the start is extrapolated from the nearest shared node, and its precision then depends on the length of the unshared stretch (Section 2.10). In the main benchmark, the report noted extrapolations of more than 200 bp only for four of the flagged sequences of Suina in mode R+PI, over 327–1,238 bp.

Start precision may decrease at extreme divergence. The deep-divergence experiment (Section 4.5) used 21 sets of 10 rotated and reverse-complemented genomes at root-to-tip depths of 0.3–1.0 substitutions per site. Pandia oriented every sequence correctly in all 21 sets, although it placed the sequences of 10 sets in more than one component. Its mean start error per case was at most 2.4 columns up to a depth of 0.4, but reached 9.3 columns at a depth of 0.5, 13.8 columns at a depth of 0.6, 29.8 columns at a depth of 0.8 and 54.5 columns at a depth of 1.0, where one sequence started 132 columns from the medoid start column. circuclust-0.5 split three sets, at depths of 0.8 and 1.0, into two to four clusters; in the two sets at a depth of 1.0, it left one and four of the ten genomes on the minority strand, and in the split sets its mean start error per case reached 2,346.8 columns. circuclust-0.3 formed one cluster in every set and oriented every sequence correctly, and its mean start error was at most 5 columns in 18 of the 21 sets, compared with 15 for Pandia, and at most 71.6 columns overall. anvi’o aborted on all 21 sets.

Partial inversions are flagged but not repaired, because a rotation and a reverse complement of the whole record cannot make an internally inverted segment collinear with its relatives. On Suina in mode R+PI, Pandia oriented all genomes correctly and flagged all 21 genomes that carried inversions. Its output, however, aligned clearly worse than the same genomes without inversions (weighted column entropy 0.147 versus 0.040). In the graph, an inverted segment cannot align to its relatives and is added as new nodes, so the path of the genome shares fewer nodes with the backbone. The flag on NC_040161.1 in Animals10 reflects the deposited sequence: its ND4 gene is annotated, and matches dugong ND4, on the strand opposite to that of the other heavy-strand genes (Section 4.2). It remains unknown whether this inversion is biological or an artifact of the assembly of this ancient-DNA mitogenome.

Because the start check estimates the offset from *k*-mers within 1.5 kb of the two starts, length differences elsewhere in the genome have little effect on it. The check flagged no start in the main benchmark, and in the simulated cases every sequence started within 10 columns of the medoid start column. Since no simulated start was displaced, however, the benchmark does not show how reliably the check detects displaced starts. The run length of 4 bp and the penalty of 20 bp of start snapping in seed mode were chosen on the simulated cases of the main benchmark. On the 80 held-out cases, which were not used for this choice, Pandia oriented every sequence correctly, and every sequence started within 10 columns of the medoid start column (Section 4.4). Its mean start error per case was at most 1.5 columns and was 0 in 77 of the 80 cases, compared with at most 3.0 columns and 0 in 79 of the 80 simulated cases of the main benchmark, so these settings did not appear to be fitted to the cases on which they were chosen.

Only animal mitogenomes, which are compact and share their gene order within most clades, were benchmarked. Plant mitogenomes, which recombine and vary in gene order, plastid genomes with inverted repeats and bacterial chromosomes may violate the assumption of one collinear frame, and the accuracy of Pandia on them remains to be tested.

## Practical guidance

A typical run is pandia -i genomes.fasta -o out/mito. It writes the rotated and oriented sequences, in input order, to out/mito.fasta, the per-sequence report to out/mito.report.tsv and the variation graph to out/mito.gfa, together with the other outputs. The default start, --start seed, suffices when only a common frame for MSA is needed. For coordinates that can be compared with an annotation, --start ref:NAME adopts the start and strand of a chosen record, and --start motif:FASTA starts every genome at a gene or motif, for example tRNA-Phe in mitogenomes (Section 2.10). All benchmark runs used the default options. At the end of a run, Pandia writes to the standard error stream the number of flagged sequences and the names of up to ten of them; an exit status of 2 indicates that some sequence could not be placed. Flagged sequences should be inspected in the report before MSA, as should sequences noted as partial alignments or with starts extrapolated over more than 200 bp. The graph contains one path per sequence, so the placement of such a sequence can also be inspected in the graph.

## Future work

Pandia already accepts plasmids and bacterial chromosomes; when the longest input exceeds 500 kb, it computes the distances of all sequences from bottom-20,000 *k*-mer sketches. Its accuracy and resource use on such genomes, however, remain to be measured; since the graph holds one node per base while it is built, memory may limit such runs. Because every sequence is aligned to the graph, the graph also relates the homologous bases of all sequences; whether it could replace the separate MSA step remains to be tested. A Bioconda package of Pandia is also planned [33].

## Data and code availability

Pandia is available at https://github.com/grenaud/pandia under the MIT license. The version used in this study, Pandia 2.0.0, is a self-contained C++ program that builds its variation graph itself and depends only on the C++ standard library and zlib. Earlier releases are available as tags of the same repository; version 0.1.0 was written in Python and built the graph with the vg toolkit, and version 1.0.0 replaced the graph by pairwise coordinate maps. Version 2.0.0 is archived on Zenodo (doi:10.5281/zenodo.25466490). The scripts that define the benchmark cases, run the tools and analyze the outputs are in the same repository (directories bench/ and analysis/), together with the accession numbers of the empirical datasets (bench_data/empirical/). The runs of anvi-reorient-genomes on the main benchmark are defined by bench/plan_anvio.json and run through the wrapper bench/anvio_reorient.py. The comparison with rotate (Supplementary Section S1) is defined by bench/plan_rotate.json and analyzed with analysis/supp_rotate.py, analysis/rotate_masked.py and analysis/rotate_masked_msa.py.

## Acknowledgments

The authors thank Shilpa Garg for co-supervising the master’s thesis of Alexandra Balicki [2], on which this work builds, and Bianca De Sanctis for bringing rotate [10] to our attention.

## Use of generative AI

The initial idea for Pandia and the idea for its algorithm came from the authors, who also made several of the research decisions of the study. Claude (Anthropic; Claude Opus 5.5), used through Claude Code, wrote the code of Pandia and revised the code of the tools of the two earlier theses [2, 17]. It also drafted the text of the manuscript and generated the figures. The authors reviewed and edited the output and take full responsibility for the content of this article.

## Footnotes

1 MAFFT option --adjustdirection.

2 mafft –retree 2 –maxiterate 0 –thread 4.

3 MstatX option -g. The MstatX limit on the number of sequences read (option -n, 500 by default) was set to *N* + 1 so that all sequences were read.

4 circuclust option -rotate, which stopped with the message ViterbiFastMem, seqs too long.

5 Command lines: pandia -i input.fasta -o out/pandia -t 4, mars -a DNA -i input.fasta -o out.fasta -m 0 -T 4, circuclust -cluster input.fasta -id X -threads 4 -rotated out.fasta -tsvout hits.tsv, with X set to 0.5 or 0.3, and anvi-reorient-genomes --fasta-txt fasta.txt -o out --skip-visualizing-alignments --threads 4, called by the wrapper script bench/anvio_reorient.py of the benchmark code. CPU time was measured with /usr/bin/time -v.

