## supplemental material for "Pandia: rotating and orienting circular genomes for multiple sequence alignment by progressive variation-graph alignment"


#### S1 Comparison with rotate

##### S1.1 Methods

The program rotate [1] rotates every sequence of a FASTA file to start at an anchor string supplied by the user. It searches the anchor on both strands of the circular sequence, allowing a set number of mismatches but no insertions or deletions, and it reverse-complements a sequence in which the anchor is found on the minus strand. A sequence in which the anchor is found more than once or not at all is not written to the output. Because rotate requires this anchor, it addresses a different task from that of Pandia, which derives a common start and strand from the sequences alone. It was therefore compared with Pandia separately from the main benchmark.

rotate was taken from commit dae61a9 of the repository richarddurbin/rotate (release v1.0) and compiled with its Makefile. As anchor, the 21-bp sequence TACGACCTCGATGTTGGATCA, which Durbin et al. [1] used to rotate 1,546 mammalian mitogenomes, was used with at most four mismatches, as in that study, and without mismatches:

```
rotate -s TACGACCTCGATGTTGGATCA -m 4 -o out.fasta input.fasta
rotate -s TACGACCTCGATGTTGGATCA -m 0 -o out.fasta input.fasta
```

This anchor occurs once in the root genome of the simulations (*Sus scrofa*, NC_000845.1). rotate was run on the same 142 input files as Pandia in the main benchmark, with the same evaluation, in a separate pass on the same machine; rotate is single-threaded. The results of Pandia are those of the main benchmark, in which Pandia version 2.0.0 was run with default options and four threads, one job at a time. Every rate below is computed over all input sequences, so that a sequence missing from the output of rotate counts as a failure.

rotate deletes every character other than A, C, G, T, N and the gap symbol, including IUPAC ambiguity codes. Such characters occur in 77 of the 639 distinct empirical records (the ten sets contain 683 records, some of which occur in more than one set). For these records, the output of rotate is not a rotation of the input sequence, and the main evaluation, which requires an exact rotation, scores them as failures. To measure only the start and strand chosen by rotate, every ambiguity code was replaced by N in the input and in the reference before rotate was run and its output evaluated; rotate keeps N. Unless stated otherwise, the results for rotate refer to these masked inputs. The simulated sequences contain no ambiguity codes.

The weighted column entropy computed by MstatX is normalized by $\ln \min(K, N)$, where $K$ is the number of distinct symbols in the alignment, the gap included, and $N$ the number of sequences.

An alignment of the output of rotate, from which the ambiguity codes have been removed, can therefore have a smaller $K$, and thus a smaller divisor and a higher entropy, than an alignment of the same sequences that keeps them. Pandia, in contrast, cuts its output sequences from the original records and therefore keeps every ambiguity code. For this reason, the entropies of rotate and Pandia in Table S2 were both computed after replacing ambiguity codes by N in the output of each tool. Because masking can reduce $K$, the entropies of Pandia in Table S2 are higher than those in Table 3 of the main text, which were computed without masking, for Hominoidea, Mammals22 and the five larger sets; they should be compared only with those of rotate.

#### S1.2 Results

On the empirical sets, the anchor was found exactly once, within four mismatches, in all genomes except the bird *Argya affinis* (MN848144.1), which rotate removed from both Sarcopterygii cases (Table S1). With masked ambiguity codes, rotate oriented on average 99.2% of the genomes of each empirical case consistently, and all genomes in 58 of the 62 cases. The remaining errors were the removed genome and two of the five partial-inversion cases of Suina; in each of these two cases, two genomes with reverse-complemented segments were placed on the minority strand. Without masking, the average was 89.3%, since every record with an ambiguity code was altered. Pandia oriented every genome correctly in every case.

On the simulated sets, the fraction of genomes that rotate retained decreased with the divergence of the set (Table S1). With up to four mismatches, it retained 96.4% of the genomes at depth 0.02 and 33.0% at depth 0.4; without mismatches, it retained 66.1% and 0%, respectively. It retained every genome in 31 of the 80 simulated cases with up to four mismatches and in 2 without mismatches. Every genome that rotate retained was on the correct strand and had a start error of at most 10 columns; its failures were thus all removals. Pandia placed every simulated genome on the correct strand and within 10 columns of the circular medoid. In the simulations, the rates of the anchor sites were drawn from the same distribution as those of all other sites, and insertions and deletions, which rotate does not tolerate, could also fall in the anchor. An anchor chosen in a conserved region of real genomes may therefore be lost less often than in the simulations; the empirical sets show the performance of rotate when the anchor is present once in nearly all genomes.

rotate took at most 0.47 s per case and 15.7 s for all 142 cases. Pandia took at most 21.7 s per case and 266 s (4.4 min) for all 142 cases. Since the two tools ran in different passes, these timings are indicative. On a common alphabet, the alignments of the outputs of the two tools had similar entropies in all empirical cases except two of the partial-inversion cases of Suina (Table S2). The median difference between rotate and Pandia over the 62 empirical cases was less than $10^{-6}$, and outside the Suina partial-inversion cases the difference did not exceed 0.0049 in absolute value. The two largest of these differences occurred in the two Sarcopterygii cases, in which the entropy of rotate was lower by 0.0027 and 0.0049, and the alignment of the output of rotate lacked the removed genome. In the two partial-inversion cases in which rotate placed two genomes on the minority strand, the entropy of its alignment was higher by 0.1211 and 0.1638; in the other three, the two entropies differed by at most 0.0012.

Table S1: Comparison of Pandia with rotate. rotate used the 21-bp anchor of Durbin et al. [1] with up to four ($m \leq 4$) or no ($m = 0$) mismatches. All values are means over the cases of a row, in percent of the input genomes. Retained: genomes written by rotate (Pandia retains all genomes). Oriented: genomes on the modal strand, after correction for database records deposited on the minority strand. Start: simulated genomes on the modal strand whose start error is at most 10 columns, where the start error is the circular distance in the true alignment from the column of the first base of the genome to the circular medoid of these columns over all genomes on the modal strand. Simulated rows pool sets of 10 to 50 genomes and the two manipulation modes (R, rotation; R+RC, rotation and reverse complement); empirical rows pool all manipulation modes. Ambiguity codes were replaced by N before rotate was run.

| | | | Retained | | Oriented | | | Start within 10 columns | | |
|---|---|---|---|---|---|---|---|---|---|---|
| Set | Cases | Genomes | $m \leq 4$ | $m = 0$ | Pandia | $m \leq 4$ | $m = 0$ | Pandia | $m \leq 4$ | $m = 0$ |
| Simulated, depth 0.02 | 15 | 10–50 | 96.4 | 66.1 | 100.0 | 96.4 | 66.1 | 100.0 | 96.4 | 66.1 |
| Simulated, depth 0.05 | 10 | 10 | 93.0 | 39.0 | 100.0 | 93.0 | 39.0 | 100.0 | 93.0 | 39.0 |
| Simulated, depth 0.1 | 20 | 10–50 | 86.7 | 18.6 | 100.0 | 86.7 | 18.6 | 100.0 | 86.7 | 18.6 |
| Simulated, depth 0.2 | 10 | 10 | 78.0 | 3.0 | 100.0 | 78.0 | 3.0 | 100.0 | 78.0 | 3.0 |
| Simulated, depth 0.3 | 15 | 10–50 | 43.5 | 0.9 | 100.0 | 43.5 | 0.9 | 100.0 | 43.5 | 0.9 |
| Simulated, depth 0.4 | 10 | 10 | 33.0 | 0.0 | 100.0 | 33.0 | 0.0 | 100.0 | 33.0 | 0.0 |
| Suina | 15 | 8 | 100.0 | 100.0 | 100.0 | 96.7 | 96.7 | – | – | – |
| Apes6 | 10 | 6 | 100.0 | 100.0 | 100.0 | 100.0 | 100.0 | – | – | – |
| Animals10 | 10 | 10 | 100.0 | 100.0 | 100.0 | 100.0 | 100.0 | – | – | – |
| Hominoidea | 10 | 18 | 100.0 | 100.0 | 100.0 | 100.0 | 100.0 | – | – | – |
| Mammals22 | 10 | 22 | 100.0 | 100.0 | 100.0 | 100.0 | 100.0 | – | – | – |
| Mammalia | 1 | 111 | 100.0 | 100.0 | 100.0 | 100.0 | 100.0 | – | – | – |
| Eutheria | 2 | 115 | 100.0 | 99.1 | 100.0 | 100.0 | 99.1 | – | – | – |
| Tetrapoda | 1 | 123 | 100.0 | 99.2 | 100.0 | 100.0 | 99.2 | – | – | – |
| Haplorrhini | 1 | 134 | 100.0 | 100.0 | 100.0 | 100.0 | 100.0 | – | – | – |
| Sarcopterygii | 2 | 136 | 99.3 | 98.5 | 100.0 | 99.3 | 98.5 | – | – | – |

Table S2: Weighted column entropy of the MAFFT alignment of the output of Pandia and of rotate ($m \leq 4$) on the empirical sets, after replacing ambiguity codes by N in both outputs, and mean wall-clock time per case. Mode: R, rotation; R+RC, rotation and reverse complement; R+PI, partial inversions followed by rotation and reverse complement. Lower entropy indicates a more conserved alignment. Entropies are means over the cases of a row; they are not comparable with those of Table 3 of the main text, which were computed without masking. Pandia used four threads and ran one job at a time.

| | | | | Entropy | | Time (s) | |
|---|---|---|---|---|---|---|---|
| Set | Mode | Cases | Genomes | Pandia | rotate | Pandia | rotate |
| Suina | R | 5 | 8 | 0.0397 | 0.0397 | 0.5 | 0.1 |
| Suina | R+RC | 5 | 8 | 0.0397 | 0.0397 | 0.6 | 0.1 |
| Suina | R+PI | 5 | 8 | 0.1468 | 0.2037 | 0.8 | 0.1 |
| Apes6 | R | 5 | 6 | 0.0766 | 0.0766 | 0.5 | 0.1 |
| Apes6 | R+RC | 5 | 6 | 0.0766 | 0.0766 | 0.5 | 0.1 |
| Animals10 | R | 5 | 10 | 0.3100 | 0.3111 | 1.3 | 0.1 |
| Animals10 | R+RC | 5 | 10 | 0.3103 | 0.3111 | 1.3 | 0.1 |
| Hominoidea | R | 5 | 18 | 0.1149 | 0.1149 | 1.3 | 0.1 |
| Hominoidea | R+RC | 5 | 18 | 0.1147 | 0.1149 | 1.3 | 0.1 |
| Mammals22 | R | 5 | 22 | 0.2271 | 0.2272 | 2.2 | 0.1 |
| Mammals22 | R+RC | 5 | 22 | 0.2269 | 0.2272 | 2.2 | 0.1 |
| Mammalia | R | 1 | 111 | 0.2459 | 0.2476 | 12.1 | 0.4 |
| Eutheria | R | 1 | 115 | 0.2310 | 0.2300 | 11.1 | 0.3 |
| Eutheria | R+RC | 1 | 115 | 0.2296 | 0.2300 | 11.8 | 0.4 |
| Tetrapoda | R | 1 | 123 | 0.2629 | 0.2616 | 20.3 | 0.4 |
| Haplorrhini | R | 1 | 134 | 0.1887 | 0.1887 | 8.4 | 0.5 |
| Sarcopterygii | R | 1 | 136 | 0.2599 | 0.2572 | 21.7 | 0.4 |
| Sarcopterygii | R+RC | 1 | 136 | 0.2621 | 0.2572 | 21.2 | 0.4 |

### S2 Additional benchmark results

#### S2.1 Main benchmark

Tables S3 and S4 give further results of the main benchmark for each group of replicates. Table S3 lists the SP score and the start error on the simulated sets, and Table S4 lists the wall time and peak memory of each tool on all sets. anvi-reorient-genomes was run with default settings, and the reference genome was chosen automatically by anvi'o. anvi'o aborted without output in 39 of the 142 cases, 26 of which were simulated; its values in both tables are means over the completed runs.

In every simulated case, the SP scores of Pandia and of circuclust differed by less than 0.001. Under R, the SP scores of MARS were also within 0.0003 of those of Pandia. Under R+RC, however, the group means of MARS ranged from 0.414 to 0.545, compared with 0.329 to 0.419 for the raw input. In 41 of the 54 simulated cases that anvi'o completed, its SP score was lower than that of Pandia; it was higher in 3 cases, by at most 0.0004, and equal in 10. The largest difference, 0.093, occurred in a case of 10 genomes at depth 0.2 under R+RC, in which the mean start error of anvi'o was 910.7 columns.

Pandia placed the start of every simulated genome in the modal orientation within 10 columns of the circular medoid. Its mean start error was zero in 79 of the 80 simulated cases and at most 3.0 columns. The two circuclust settings gave identical start errors. Their mean start error was zero in 67 cases and at most 6.6 columns, and 99.1% of the genomes started within 10 columns of the medoid. The mean start error of anvi'o was zero in 14 of its 54 completed simulated cases, with a median of 2.1 columns, and 85.0% of the genomes in these cases started within 10 columns of the medoid. Its group means increased with depth, from at most 1.0 column at depths 0.02 and 0.05 to 32.2 and 204 columns at depth 0.2 under R and R+RC, respectively. anvi'o labeled 1,719 of the 1,970 genomes of its completed runs as Trustworthy, 233 as Somewhat OK and 18 as Not trustworthy; of the simulated genomes with these labels, 769 of 882, 9 of 30 and 0 of 3, respectively, started within 10 columns of the medoid. Under R+RC, the group means of the start error of MARS ranged from 544 to 2,721 columns.

On the sets of 6 to 50 genomes, Pandia took 0.5–4.3 s per case, circuclust 0.9–25.5 s (either setting), anvi'o 3.2–20.1 s and MARS 66–1,327 s. On the sets of 111 to 136 genomes, they took 8.4–21.7 s, 38.7–124.7 s, 29.8–47.9 s and 5,160–10,961 s, respectively. The times of anvi'o refer to its completed runs; its aborted runs stopped after 1.8–2.3 s. With either setting, the median ratio of the wall time of circuclust to that of Pandia over the 142 cases was 3.9; circuclust-0.5 was faster than Pandia in three simulated cases and circuclust-0.3 in two of them. Over the 103 cases that anvi'o completed, the median ratio of the wall time of anvi'o to that of Pandia was 6.0. The peak memory of Pandia was at most 295 MB, compared with up to 2,810 MB for circuclust and 334–521 MB for anvi'o. These wall times come from different passes on the same machine (main text, Section Tools, settings and hardware). Pandia, each circuclust setting and anvi'o were run in separate passes with four threads per job, Pandia one job at a time and circuclust and anvi'o two jobs at a time. MARS was run in an earlier pass with two jobs at a time and four threads per job, and four of its runs were repeated under the same conditions. MAFFT evaluations of finished runs overlapped the passes of circuclust, anvi'o and MARS and followed the timed runs of Pandia; therefore, the wall times and their ratios are indicative.

Table S3: SP score and start error on the simulated sets, per group of replicates (means over replicates). Mode: R, rotation; R+RC, rotation and reverse complement with probability 0.5. sim: simulated; $n$: number of genomes; $d$: tree depth; reps: replicates. SP score: fraction of the residue pairs that share a column in the true alignment and also share a column in the MAFFT alignment of the output. Start error: circular distance, in columns of the true alignment, from the column of the first base of a genome to the circular medoid of these columns over all genomes in the modal orientation, averaged over these genomes. P, PANDIA; C, circuclust with a minimum identity of 0.5; C3, circuclust with a minimum identity of 0.3; M, MARS; A, anvi’o (anvi-reorient-genomes, default settings, reference chosen automatically); in, raw input. For anvi’o, means are over the completed runs; †, some runs of the group aborted; ×, all runs of the group aborted.

| | | | SP score | | | | | | start error | | | | |
|---|---|---|---|---|---|---|---|---|---|---|---|---|---|
| group | mode | reps | P | C | C3 | M | A | in | P | C | C3 | M | A |
| sim $n$=10, $d$=0.02 | R | 5 | 0.9992 | 0.9992 | 0.9992 | 0.9992 | 0.9991 | 0.7050 | 0.0 | 0.0 | 0.0 | 0.0 | 1.0 |
| sim $n$=10, $d$=0.05 | R | 5 | 0.9975 | 0.9975 | 0.9975 | 0.9975 | 0.9974 | 0.6886 | 0.0 | 0.0 | 0.0 | 0.0 | 0.7 |
| sim $n$=10, $d$=0.1 | R | 5 | 0.9941 | 0.9942 | 0.9942 | 0.9942 | 0.9936 | 0.6914 | 0.0 | 0.0 | 0.0 | 0.7 | 6.8 |
| sim $n$=10, $d$=0.2 | R | 5 | 0.9812 | 0.9812 | 0.9812 | 0.9812 | 0.9794† | 0.7289 | 0.0 | 0.0 | 0.0 | 0.1 | 32.2† |
| sim $n$=10, $d$=0.3 | R | 5 | 0.9641 | 0.9642 | 0.9642 | 0.9641 | × | 0.6872 | 0.0 | 0.0 | 0.0 | 0.0 | × |
| sim $n$=10, $d$=0.4 | R | 5 | 0.9412 | 0.9411 | 0.9411 | 0.9412 | × | 0.6486 | 0.0 | 1.7 | 1.7 | 1.1 | × |
| sim $n$=10, $d$=0.02 | R+RC | 5 | 0.9992 | 0.9992 | 0.9992 | 0.4295 | 0.9992 | 0.3522 | 0.0 | 0.0 | 0.0 | 1,779 | 0.1 |
| sim $n$=10, $d$=0.05 | R+RC | 5 | 0.9980 | 0.9979 | 0.9979 | 0.4212 | 0.9979 | 0.3426 | 0.0 | 0.0 | 0.0 | 1,570 | 0.7 |
| sim $n$=10, $d$=0.1 | R+RC | 5 | 0.9938 | 0.9938 | 0.9938 | 0.5448 | 0.9933 | 0.4188 | 0.0 | 0.0 | 0.0 | 544 | 4.9 |
| sim $n$=10, $d$=0.2 | R+RC | 5 | 0.9819 | 0.9818 | 0.9818 | 0.4143 | 0.9613 | 0.3478 | 0.0 | 0.4 | 0.4 | 1,976 | 204 |
| sim $n$=10, $d$=0.3 | R+RC | 5 | 0.9621 | 0.9622 | 0.9622 | 0.4552 | × | 0.3385 | 0.6 | 0.2 | 0.2 | 1,137 | × |
| sim $n$=10, $d$=0.4 | R+RC | 5 | 0.9474 | 0.9475 | 0.9475 | 0.4471 | × | 0.3288 | 0.0 | 0.1 | 0.1 | 1,174 | × |
| sim $n$=25, $d$=0.02 | R | 3 | 0.9991 | 0.9991 | 0.9991 | 0.9991 | 0.9991 | 0.7016 | 0.0 | 0.0 | 0.0 | 0.0 | 0.0 |
| sim $n$=25, $d$=0.1 | R | 3 | 0.9943 | 0.9943 | 0.9943 | 0.9943 | 0.9941 | 0.7005 | 0.0 | 0.0 | 0.0 | 0.0 | 2.3 |
| sim $n$=25, $d$=0.3 | R | 3 | 0.9625 | 0.9624 | 0.9624 | 0.9626 | × | 0.6784 | 0.0 | 2.3 | 2.3 | 0.0 | × |
| sim $n$=25, $d$=0.1 | R+RC | 3 | 0.9931 | 0.9934 | 0.9934 | 0.4330 | 0.9924 | 0.3616 | 0.0 | 0.0 | 0.0 | 2,721 | 10.5 |
| sim $n$=50, $d$=0.02 | R | 2 | 0.9993 | 0.9993 | 0.9993 | 0.9993 | 0.9993 | 0.6797 | 0.0 | 0.0 | 0.0 | 0.0 | 0.0 |
| sim $n$=50, $d$=0.1 | R | 2 | 0.9939 | 0.9939 | 0.9939 | 0.9939 | 0.9931 | 0.6566 | 0.0 | 0.0 | 0.0 | 0.0 | 8.9 |
| sim $n$=50, $d$=0.3 | R | 2 | 0.9649 | 0.9648 | 0.9648 | 0.9649 | × | 0.6367 | 0.0 | 1.4 | 1.4 | 0.0 | × |
| sim $n$=50, $d$=0.1 | R+RC | 2 | 0.9942 | 0.9939 | 0.9939 | 0.4201 | 0.9933 | 0.3563 | 0.0 | 0.0 | 0.0 | 1,694 | 6.6 |

Table S4: Wall time and peak memory per group of replicates (means over replicates; for anvi'o, means over the completed runs). Every tool used four threads. Peak memory: maximum of the summed resident set size of all processes of a run (1 MB = $2^{20}$ bytes). R+PI: partial inversions followed by rotation and reverse complement. PANDIA, circuclust, anvi'o and MARS were run in different passes on the same machine; therefore, the comparison of wall times is indicative. An aborted run of anvi'o stopped after 1.8–2.3 s and is not included. Other abbreviations and marks as in Table S3.

| | | | wall time (s) | | | | | peak memory (MB) | | | | |
|---|---|---|---|---|---|---|---|---|---|---|---|---|
| group | mode | reps | P | C | C3 | M | A | P | C | C3 | M | A |
| sim $n$=10, $d$=0.02 | R | 5 | 0.6 | 2.8 | 2.8 | 126 | 4.6 | 26 | 126 | 139 | 1,076 | 353 |
| sim $n$=10, $d$=0.05 | R | 5 | 0.7 | 2.8 | 2.9 | 136 | 4.7 | 27 | 141 | 135 | 1,090 | 380 |
| sim $n$=10, $d$=0.1 | R | 5 | 0.9 | 4.2 | 4.3 | 131 | 4.5 | 28 | 157 | 165 | 1,113 | 364 |
| sim $n$=10, $d$=0.2 | R | 5 | 1.0 | 2.4 | 2.6 | 139 | $4.4^{\dagger}$ | 30 | 145 | 139 | 1,172 | $347^{\dagger}$ |
| sim $n$=10, $d$=0.3 | R | 5 | 1.0 | 2.5 | 2.5 | 140 | × | 30 | 173 | 172 | 1,196 | × |
| sim $n$=10, $d$=0.4 | R | 5 | 1.1 | 3.2 | 3.3 | 148 | × | 32 | 225 | 228 | 1,262 | × |
| sim $n$=10, $d$=0.02 | R+RC | 5 | 0.6 | 2.1 | 2.2 | 154 | 5.0 | 26 | 125 | 125 | 1,493 | 352 |
| sim $n$=10, $d$=0.05 | R+RC | 5 | 0.7 | 4.3 | 4.3 | 148 | 5.1 | 26 | 205 | 202 | 1,378 | 361 |
| sim $n$=10, $d$=0.1 | R+RC | 5 | 0.9 | 2.9 | 3.0 | 151 | 4.9 | 28 | 147 | 147 | 1,474 | 360 |
| sim $n$=10, $d$=0.2 | R+RC | 5 | 1.0 | 2.8 | 2.7 | 156 | 5.0 | 30 | 193 | 196 | 1,556 | 364 |
| sim $n$=10, $d$=0.3 | R+RC | 5 | 1.1 | 1.5 | 1.5 | 157 | × | 31 | 79 | 79 | 1,424 | × |
| sim $n$=10, $d$=0.4 | R+RC | 5 | 1.1 | 3.0 | 3.0 | 164 | × | 32 | 203 | 203 | 1,467 | × |
| sim $n$=25, $d$=0.02 | R | 3 | 1.1 | 2.0 | 1.9 | 452 | 8.0 | 35 | 133 | 132 | 1,083 | 343 |
| sim $n$=25, $d$=0.1 | R | 3 | 1.6 | 4.0 | 4.1 | 440 | 9.2 | 40 | 207 | 244 | 1,155 | 346 |
| sim $n$=25, $d$=0.3 | R | 3 | 2.3 | 3.6 | 3.6 | 486 | × | 43 | 184 | 187 | 1,316 | × |
| sim $n$=25, $d$=0.1 | R+RC | 3 | 1.6 | 3.7 | 3.8 | 500 | 10 | 40 | 279 | 273 | 1,767 | 355 |
| sim $n$=50, $d$=0.02 | R | 2 | 2.2 | 7.0 | 6.5 | 1,135 | 16 | 51 | 402 | 402 | 1,097 | 371 |
| sim $n$=50, $d$=0.1 | R | 2 | 2.9 | 15 | 15 | 1,214 | 15 | 57 | 907 | 993 | 1,219 | 358 |
| sim $n$=50, $d$=0.3 | R | 2 | 4.3 | 7.2 | 7.4 | 1,318 | × | 62 | 420 | 413 | 1,494 | × |
| sim $n$=50, $d$=0.1 | R+RC | 2 | 2.6 | 5.2 | 5.2 | 1,258 | 20 | 56 | 226 | 235 | 1,929 | 361 |
| Suina | R | 5 | 0.5 | 2.8 | 2.8 | 99 | 4.3 | 24 | 202 | 202 | 1,081 | 367 |
| Suina | R+RC | 5 | 0.6 | 2.9 | 2.8 | 126 | 4.7 | 25 | 202 | 202 | 1,507 | 348 |
| Suina | R+PI | 5 | 0.8 | 2.8 | 2.8 | 132 | 4.8 | 34 | 174 | 174 | 1,650 | 351 |
| Apes6 | R | 5 | 0.5 | 6.1 | 6.1 | 68 | 3.3 | 24 | 281 | 317 | 1,066 | 389 |
| Apes6 | R+RC | 5 | 0.5 | 6.2 | 6.0 | 76 | 3.6 | 24 | 321 | 330 | 1,274 | 351 |
| Animals10 | R | 5 | 1.3 | 7.1 | 7.2 | 176 | × | 33 | 471 | 471 | 1,424 | × |
| Animals10 | R+RC | 5 | 1.3 | 6.9 | 6.8 | 167 | × | 34 | 437 | 437 | 1,645 | × |
| Hominoidea | R | 5 | 1.3 | 6.8 | 6.7 | 297 | 6.6 | 35 | 1,023 | 983 | 1,067 | 357 |
| Hominoidea | R+RC | 5 | 1.3 | 6.7 | 6.7 | 372 | 7.2 | 35 | 1,032 | 976 | 1,611 | 360 |
| Mammals22 | R | 5 | 2.2 | 10 | 10 | 443 | 7.6 | 43 | 1,253 | 1,263 | 1,157 | 363 |
| Mammals22 | R+RC | 5 | 2.2 | 11 | 11 | 515 | 8.8 | 43 | 1,247 | 1,240 | 1,615 | 358 |
| Mammalia | R | 1 | 12 | 42 | 42 | 5,940 | 48 | 125 | 1,930 | 1,710 | 1,834 | 378 |
| Eutheria | R | 1 | 11 | 39 | 39 | 5,898 | 30 | 129 | 1,111 | 1,398 | 1,823 | 360 |
| Eutheria | R+RC | 1 | 12 | 41 | 41 | 6,383 | 42 | 129 | 1,193 | 1,254 | 2,093 | 350 |
| Tetrapoda | R | 1 | 20 | 125 | 124 | 8,318 | × | 243 | 2,463 | 2,810 | 2,260 | × |
| Haplorrhini | R | 1 | 8.4 | 43 | 44 | 5,160 | 40 | 126 | 1,474 | 1,431 | 1,260 | 377 |
| Sarcopterygii | R | 1 | 22 | 122 | 123 | 10,961 | × | 295 | 2,597 | 2,362 | 2,588 | × |
| Sarcopterygii | R+RC | 1 | 21 | 118 | 117 | 9,773 | × | 256 | 2,432 | 2,485 | 2,920 | × |

#### S2.2 Deep divergence

Figure S1 shows the start error and orientation accuracy of Pandia and circuclust on the 21 deep-divergence sets (main text, Section Further experiments). Pandia oriented every genome correctly in all 21 sets. Its mean start error per set was at most 13.8 columns up to depth 0.6 and reached 29.8 and 54.5 columns at depths 0.8 and 1.0, respectively. circuclust-0.5 misoriented genomes in both sets at depth 1.0, with orientation accuracies of 0.900 and 0.600, and its mean start error exceeded 2,000 columns in one set at each of the depths 0.8 and 1.0. circuclust-0.3 oriented every genome correctly, and its mean start error per set was at most 71.6 columns. anvi-reorient-genomes aborted on all 21 sets with the same error as in the main benchmark: minimap2, run with the preset `asm5` that anvi'o uses to align the genomes to the reference, returned no alignment for at least one genome.

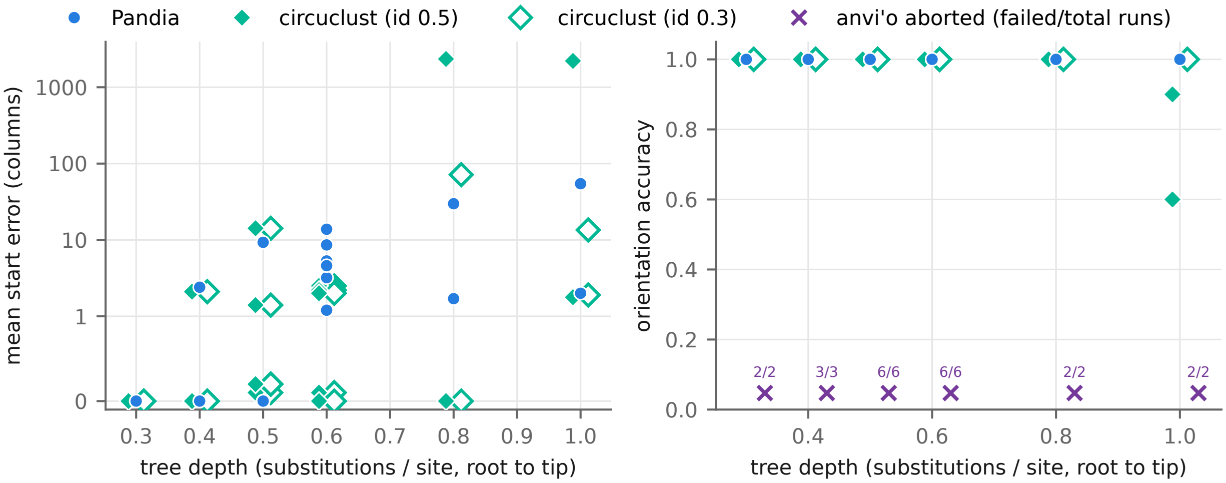


Figure S1: Start error and orientation accuracy on the 21 deep-divergence sets of 10 simulated genomes, each rotated and reverse-complemented with probability 0.5 (R+RC), as a function of tree depth (root-to-tip substitutions per site). Left: mean start error per set, in columns of the true alignment, on an axis that is linear below 1 and logarithmic above. Right: orientation accuracy per set. Each point is one set; the series are offset slightly along the $x$ axis. The two circuclust settings are labeled by their minimum identity (id); circuclust-0.3 is drawn with hollow diamonds. anvi'o aborted on every set and therefore has no points; the purple crosses in the right panel give the number of aborted runs out of all runs at each depth (2/2, 3/3, 6/6, 6/6, 2/2 and 2/2 at depths 0.3, 0.4, 0.5, 0.6, 0.8 and 1.0).

### S3 Held-out simulations

The design of the held-out simulations, which test the start-snapping parameters of Pandia on data not used to choose them, is described in the main text (Section Further experiments), and their results are summarized there (Section Held-out simulations). Table S5 gives the results per group of replicates. anvi-reorient-genomes was run on these cases in the same way as in the main benchmark.

Pandia and both circuclust settings oriented every genome correctly in all 80 cases, and the two circuclust settings gave identical results in every case. The mean start error of Pandia was zero in 77 of the 80 cases and at most 1.5 columns, compared with zero in 79 and at most 3.0 columns on the 80 simulated cases of the main benchmark; in both, every genome started within 10 columns of the circular medoid. The mean start error of circuclust was zero in 67 cases and at most 9.9 columns, and 99.5% of the genomes started within 10 columns of the medoid. In the per-case comparison, Pandia was better than each circuclust setting in one case and worse in one, both times by entropy, and tied in the remaining 78.

anvi'o aborted in 27 of the 80 cases: in all cases at depths 0.3 and 0.4 and in two of the five R cases of 10 genomes at depth 0.2. In three of the completed cases at depth 0.2, anvi'o assigned the status Failed to one or two genomes, four in total, and did not write them; these genomes count as not correctly oriented. In the 53 completed cases, the mean start error of anvi'o was zero in 10 and at most 155.2 columns, and 85.4% of the genomes started within 10 columns of the medoid. Its SP score was lower than that of Pandia in 40 of these cases, higher in 5 and equal in 8. Pandia was better than anvi'o in 46 cases, 27 of them because anvi'o aborted, 3 by orientation and 16 by entropy, and tied in 34; anvi'o was better in none.

Table S5: Results of the held-out simulations per group of replicates (means over replicates). $n$: number of genomes; $d$: tree depth. Orientation accuracy: fraction of genomes in the modal orientation; a genome that anvi'o did not write counts as not correctly oriented. Entropy: weighted column entropy of the MAFFT alignment of the output (lower is better). SP score and start error as in Table S3. The raw input was not evaluated on these cases. Other abbreviations and marks as in Table S3.

| | | | | orientation accuracy | | | | entropy | | | | SP score | | | | start error | | | |
|---|---|---|---|---|---|---|---|---|---|---|---|---|---|---|---|---|---|---|---|
| $n$ | $d$ | mode | reps | P | C | C3 | A | P | C | C3 | A | P | C | C3 | A | P | C | C3 | A |
| 10 | 0.02 | R | 5 | 1.000 | 1.000 | 1.000 | 1.000 | 0.030 | 0.030 | 0.030 | 0.030 | 0.9991 | 0.9991 | 0.9991 | 0.9990 | 0.0 | 0.0 | 0.0 | 0.5 |
| 10 | 0.05 | R | 5 | 1.000 | 1.000 | 1.000 | 1.000 | 0.067 | 0.067 | 0.067 | 0.067 | 0.9976 | 0.9976 | 0.9976 | 0.9975 | 0.0 | 0.0 | 0.0 | 0.5 |
| 10 | 0.1 | R | 5 | 1.000 | 1.000 | 1.000 | 1.000 | 0.118 | 0.118 | 0.118 | 0.118 | 0.9940 | 0.9940 | 0.9940 | 0.9935 | 0.0 | 0.0 | 0.0 | 7.3 |
| 10 | 0.2 | R | 5 | 1.000 | 1.000 | 1.000 | 0.900† | 0.177 | 0.177 | 0.177 | 0.176† | 0.9814 | 0.9814 | 0.9814 | 0.9792† | 0.0 | 0.0 | 0.0 | 16.9† |
| 10 | 0.3 | R | 5 | 1.000 | 1.000 | 1.000 | × | 0.242 | 0.242 | 0.242 | × | 0.9604 | 0.9604 | 0.9604 | × | 0.2 | 0.1 | 0.1 | × |
| 10 | 0.4 | R | 5 | 1.000 | 1.000 | 1.000 | × | 0.268 | 0.268 | 0.268 | × | 0.9463 | 0.9463 | 0.9463 | × | 0.0 | 0.1 | 0.1 | × |
| 10 | 0.02 | R+RC | 5 | 1.000 | 1.000 | 1.000 | 1.000 | 0.027 | 0.027 | 0.027 | 0.027 | 0.9994 | 0.9993 | 0.9993 | 0.9993 | 0.0 | 0.0 | 0.0 | 0.2 |
| 10 | 0.05 | R+RC | 5 | 1.000 | 1.000 | 1.000 | 1.000 | 0.068 | 0.068 | 0.068 | 0.068 | 0.9974 | 0.9974 | 0.9974 | 0.9974 | 0.0 | 0.0 | 0.0 | 0.3 |
| 10 | 0.1 | R+RC | 5 | 1.000 | 1.000 | 1.000 | 1.000 | 0.115 | 0.114 | 0.114 | 0.115 | 0.9941 | 0.9941 | 0.9941 | 0.9939 | 0.0 | 0.0 | 0.0 | 2.3 |
| 10 | 0.2 | R+RC | 5 | 1.000 | 1.000 | 1.000 | 0.980 | 0.181 | 0.181 | 0.181 | 0.186 | 0.9830 | 0.9830 | 0.9830 | 0.9771 | 0.0 | 0.6 | 0.6 | 60.1 |
| 10 | 0.3 | R+RC | 5 | 1.000 | 1.000 | 1.000 | × | 0.213 | 0.213 | 0.213 | × | 0.9658 | 0.9658 | 0.9658 | × | 0.0 | 2.1 | 2.1 | × |
| 10 | 0.4 | R+RC | 5 | 1.000 | 1.000 | 1.000 | × | 0.280 | 0.280 | 0.280 | × | 0.9413 | 0.9413 | 0.9413 | × | 0.3 | 1.3 | 1.3 | × |
| 25 | 0.02 | R | 3 | 1.000 | 1.000 | 1.000 | 1.000 | 0.035 | 0.035 | 0.035 | 0.035 | 0.9992 | 0.9992 | 0.9992 | 0.9992 | 0.0 | 0.0 | 0.0 | 0.1 |
| 25 | 0.1 | R | 3 | 1.000 | 1.000 | 1.000 | 1.000 | 0.129 | 0.129 | 0.129 | 0.130 | 0.9943 | 0.9943 | 0.9943 | 0.9935 | 0.0 | 0.0 | 0.0 | 8.1 |
| 25 | 0.3 | R | 3 | 1.000 | 1.000 | 1.000 | × | 0.260 | 0.260 | 0.260 | × | 0.9648 | 0.9648 | 0.9648 | × | 0.0 | 0.1 | 0.1 | × |
| 25 | 0.1 | R+RC | 3 | 1.000 | 1.000 | 1.000 | 1.000 | 0.131 | 0.131 | 0.131 | 0.132 | 0.9936 | 0.9933 | 0.9933 | 0.9927 | 0.0 | 0.5 | 0.5 | 6.0 |
| 50 | 0.02 | R | 2 | 1.000 | 1.000 | 1.000 | 1.000 | 0.042 | 0.042 | 0.042 | 0.042 | 0.9990 | 0.9990 | 0.9990 | 0.9989 | 0.0 | 0.0 | 0.0 | 1.2 |
| 50 | 0.1 | R | 2 | 1.000 | 1.000 | 1.000 | 1.000 | 0.134 | 0.134 | 0.134 | 0.135 | 0.9939 | 0.9939 | 0.9939 | 0.9934 | 0.0 | 0.0 | 0.0 | 6.8 |
| 50 | 0.3 | R | 2 | 1.000 | 1.000 | 1.000 | × | 0.253 | 0.253 | 0.253 | × | 0.9656 | 0.9658 | 0.9658 | × | 0.0 | 0.1 | 0.1 | × |
| 50 | 0.1 | R+RC | 2 | 1.000 | 1.000 | 1.000 | 1.000 | 0.143 | 0.143 | 0.143 | 0.143 | 0.9929 | 0.9929 | 0.9929 | 0.9925 | 0.0 | 0.0 | 0.0 | 4.9 |
